# Large-scale, mechanistic insight into missplicing, intra-gene epistasis and its relevance to human cancer

**DOI:** 10.64898/2026.11.28.769884

**Authors:** Nicolas Lynn, Tamir Tuller

**Author notes:** Correspondence (TT).

## Abstract

Cancer genomes are typically interpreted one variant at a time, yet two variants in the same splice-recognition window can jointly reshape pre-mRNA splicing into outcomes neither produces alone. Because this joint effect is encoded in the sequence encountered by the spliceosome, it can be predicted from an individual patient’s genome without the cohort recurrence required by frequency-based methods. We score splicing epistasis as the deviation of the predicted joint splice outcome from the additive expectation of each variant alone, yielding an unsupervised, training-free residual over an ensemble of pre-trained splice predictors. We benchmark this residual against saturation-mutagenesis libraries in FAS and MST1R/RON, as well as experimentally resolved case studies, including a KRAS drug-resistance double variant.

Multiple observations support its biological relevance. Predicted splicing-epistatic pairs are enriched among clinically unresolved variants in ClinVar and, in tumors carrying both variants as putative-cis pairs, track altered RNA-seq junction usage in a way that is absent when only one of the two variants is present. These same pairs are modestly depleted in healthy human genomes. Across clinically annotated TCGA cases, the classifier nominates candidate splicing-epistatic pairs in 22% of patients. Although these pairs are almost always private at the sequence level, they converge at the splice-junction level: in dozens of genes, including TP53, different variant pairs in different patients independently target the same splice site. These events may also have clinical relevance. In a hypothesis-generating treatment analysis, a predicted AOX1 splicing-epistatic pair modified the survival association of cyclophosphamide exposure, an AOX1-metabolized chemotherapy. Together, these findings support splicing epistasis as a sequence-derivable dimension of cancer variation and a potential target for splice-modulating modalities, including antisense oligonucleotides. This framework makes splicing epistasis mechanistically searchable at cohort scale for the first time.

## INTRODUCTION

Characterizing how individual mutations drive oncogenic transformation remains a central challenge in cancer biology. Most efforts focus on single non-silent mutations with predictable amino acid consequences, a productive search space for therapeutic discovery. Mounting evidence, however, shows that variants without obvious protein-coding effects can also influence tumor progression and prognosis [1–10]. These seemingly silent variants include synonymous substitutions, intronic and UTR variants, and mutations in other regulatory contexts. Although they do not directly alter protein sequence, they can change protein identity indirectly by perturbing the processes that define the mature coding transcript, most prominently splicing. Characterizing these variants is therefore necessary to improve our understanding of cancer variation and to identify new therapeutic opportunities.

Splicing is a particularly fertile substrate for these indirect effects [11]. Splice-site recognition is vulnerable to local sequence perturbation: canonical donor and acceptor motifs are short and degenerate (the U2-type 5′ splice-site consensus spans only ∼9 nucleotides), and their use is co-determined by exonic and intronic enhancers and silencers distributed from tens to thousands of nucleotides around the splice junction [12]. Two variants carried on the same copy of a gene, or in cis, can jointly alter this dense regulatory neighborhood and change splice-site usage in ways neither variant produces alone. Here, we focus on pairs of SNVs close enough to fall within the same local splice-recognition window, operationally variants separated by up to ∼100 nt. More broadly, when the combined effect of two variants is not simply the sum of their individual effects, the variants are said to be epistatic. We refer to this non-additive joint effect on splicing as splicing epistasis.

A KRAS drug-resistance allele illustrates this principle at a single locus. In this case, the Q61K missense substitution creates a cryptic donor splice site that diverts splicing away from the canonical donor. On its own, therefore, Q61K truncates the transcript before the mutant codon can be translated, preventing expression of the protein-level resistance allele. A synonymous G60G substitution in cis disrupts this cryptic donor, restores canonical splicing, and permits expression of the full-length Q61K protein, which then confers resistance to osimertinib [3]. The same splicing logic also creates a therapeutic vulnerability: an antisense oligonucleotide directed against the resistance-associated splice pattern reduced tumor size in mouse models [3]. Thus, the functional outcome is determined not by either variant in isolation, but by the two-variant sequence presented to the spliceosome. Q61K alone is not expressed at the protein level, G60G alone is synonymous, and only the cis combination produces the resistance phenotype.

This pattern is not unique to KRAS. Saturation-mutagenesis studies of FAS exon 6 and the MST1R/RON exon-11 minigene library have identified non-additive splicing effects between specific cis double-mutant and higher-order constructs [13–15]. A cis double-mutant PIK3CA allele likewise produces a phenotype that neither constituent mutation produces alone [16]. Other minigene and high-throughput splicing studies have reported analogous combinatorial behavior [17–19]. Yet these examples remain a small set of experimentally characterized loci, reflecting the cost and scale limits of direct functional assays. Whether local splicing epistasis is a widespread feature of cancer genomes, rather than a collection of isolated cases, remains unknown; establishing its prevalence is a central aim of this work.

The best-established way to ask whether two variants are functionally related is to look across a cohort and test whether their co-occurrence exceeds what would be expected from mutational processes alone. Selection-based frameworks formalize this logic at the level of genes, gene pairs, or small sets of driver genes, and related studies have paired cohort enrichment with experimental validation to show that recurrent nonsynonymous variant pairs within oncogenes can drive non-additive protein function [20–25]. These approaches are powerful, but they share a single currency: cohort recurrence. They require a candidate pair to appear in enough tumors to distinguish selection from chance, and they generally return gene- or gene-pair-level evidence of selection rather than a base-resolution account of what a specific pair does.

Splicing epistasis poses a different question. It asks not whether a joint state has been selected often enough to leave a statistical footprint, but what that joint state does to the transcript when read by the spliceosome. This distinction matters because local splice-disrupting variant pairs need not recur at the same sequence positions across patients. Different private pairs can perturb the same splice site, while any individual pair may be observed only once. At the short inter-variant distances where local splicing epistasis acts, apparent co-occurrence can also reflect clustered mutational processes, including doublet base substitutions, kataegis, and APOBEC-context tandem mutations, rather than selection on the joint state [26–28]. Finally, protein-centric recurrence analyses often exclude synonymous and non-coding variants or use them as neutral baselines, even though these are precisely the variants through which splicing effects can arise.

These limitations motivate a sequence-based approach to splicing epistasis. Recent deep-learning splice predictors make it possible to score splice-site usage directly from local sequence context, including patient-specific sequences that contain one variant, two variants, or neither. Rather than asking whether a variant pair appears across tumors more often than expected, the approach developed here asks whether the local two-variant sequence produces a non-additive splicing prediction. We build on Oncosplice, a previously established splicing-based pathogenicity scorer for individual variants [29]. Oncosplice uses deep-learning splice-site predictors to compute per-position splice-site probabilities under wild-type and single-mutant sequences, then translates the resulting deviation into a functional pathogenicity score. Here, we repurpose this single-variant framework as the per-context engine of an epistasis classifier.

For each candidate pair of SNVs falling within the same local splice-recognition window, we compute splice-site predictions in four sequence contexts: wild type, each single variant, and the joint double-variant sequence. We define splicing epistasis as the residual between the predicted joint outcome and the additive expectation obtained by summing each variant’s deviation from wild type. This residual measures how far the pair departs from what the two variants would be expected to do if their effects simply added. Pairs whose residual exceeds a fixed threshold are classified as synergistic, when the joint context produces a splicing change absent from both single-variant predictions, or rescue, when one variant suppresses a splicing change predicted from the other. We score each pair with four independent splice predictors — Pangolin [30], SpliceAI [12], Spliceformer [31], and OpenSpliceAI [32] — and aggregate their predictions across engines, reflecting the different inductive biases of splice predictors and the absence of an a priori basis for selecting a single engine at any given locus.

We do not interpret cohort co-occurrence as evidence of selection on the joint state, and instead treat variant-pair frequency descriptively. When selection on the joint state is specifically at issue, we test it using a matched-arms case-control design in healthy germline cohorts, asking whether predicted splicing-epistatic combinations are depleted from observed double-variant configurations after matching the corresponding single-variant backgrounds.

We then validate this computational, sequence-level pipeline for detecting and classifying pairwise intragenic splicing epistasis and apply it across population, clinical, and tumor cohorts to estimate the prevalence of local splicing epistasis and identify settings in which it may carry clinical relevance. The conceptual basis of the epistasis residual is summarized in Figure 1.

**Figure 1.**
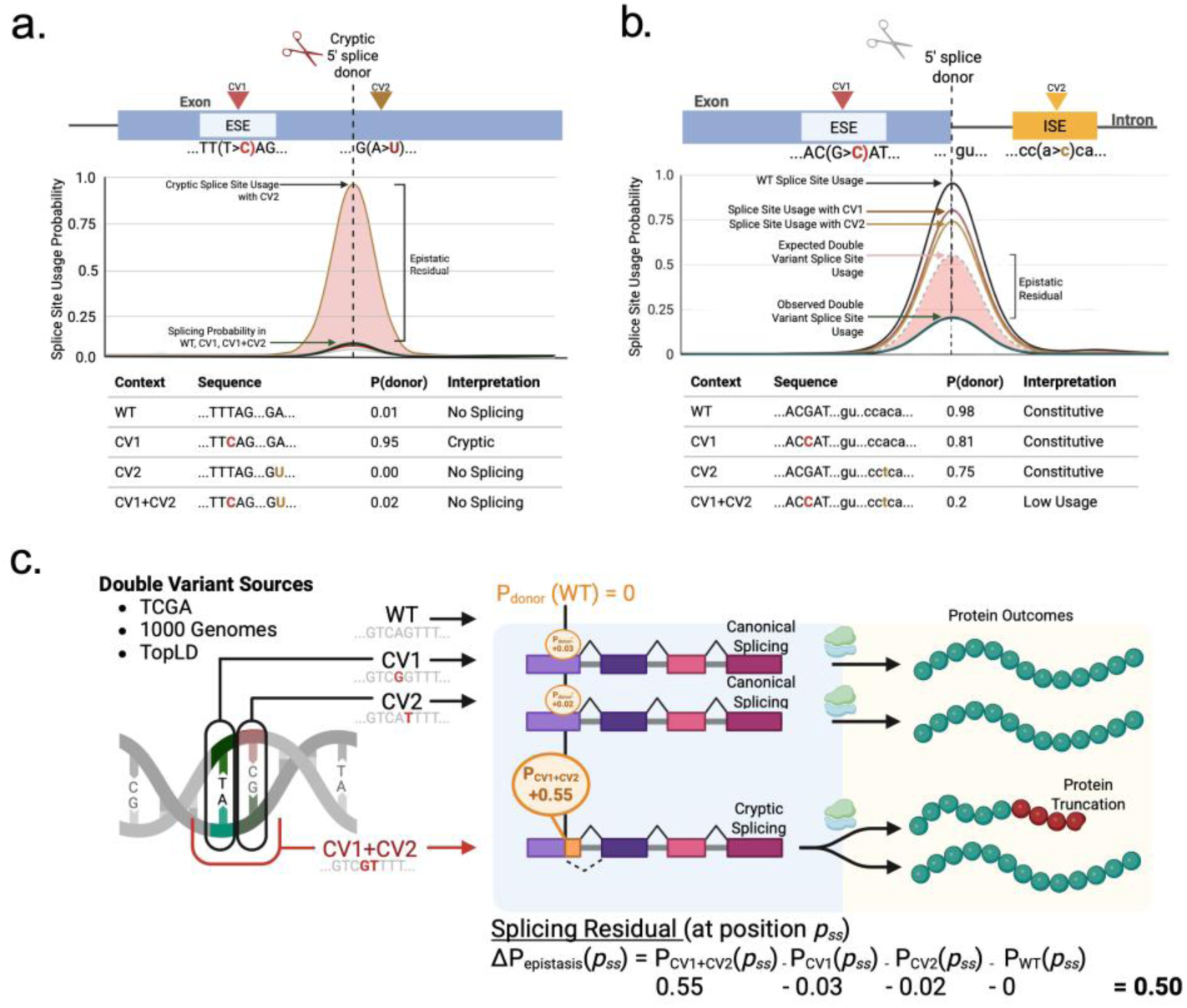
Conceptual basis of the splicing-epistasis residual. Two cis-configured candidate variants (CV1, CV2) are evaluated for their joint effect on a splice-site probability predicted by an ensemble of pre-trained splice-site engines. **(A)** Cryptic-donor activation rescued by a partner variant. CV1 (T>C in an exonic splicing enhancer, ESE) activates a cryptic 5′ donor that the wild-type sequence does not use; CV2 (A>U) alone has no effect on the same donor; together the two variants in cis suppress the cryptic donor and restore the canonical state. The per-context donor-usage probabilities are shown in the table, and the epistatic residual at the cryptic site is the bracketed quantity between the cryptic-active CV1 trace and the rescued CV1+CV2 trace. **(B)** Deletion synergy at a canonical donor. CV1 and CV2 each weakly perturb a canonical 5′ donor (ESE-resident and ISE-resident respectively), producing a small drop in donor usage; together in cis they collapse donor usage by a much larger amount than the additive sum of their single-variant effects. The bracketed residual is the gap between the additive expectation (dashed pale-pink trace) and the observed CV1+CV2 trace (solid). **(C)** Definition of the residual at any splice-site position p_ss. Double-variant pairs are drawn from TCGA (somatic), 1000 Genomes (germline), and TopLD (linked variants in the population). For each pair, splice-site probabilities at p_ss are computed in four sequence contexts — wild-type, CV1 alone, CV2 alone, and CV1 + CV2 — through the ensemble; the splicing residual is ΔP_epistasis_(p_ss_) = P_CV1+CV2_(p_ss_) − P_CV1_(p_ss_) − *P_CV_*_2_(*p_ss_*) + *P_WT_*(*p_ss_*)*. In the worked example, the joint context introduces a cryptic donor with P* = +0.55 *absent in any single-variant context (P_CV_*_1_ = +0.03*, P_CV_*_2_ = +0.02*, P_WT_* = 0*), yielding* Δ*P_epistasis_* = +0.50 *— a synergistic call that, downstream of splicing, may produce protein truncation*.

## RESULTS

### A residual-based cross-engine classifier for non-additive splicing interactions, benchmarked from single substitutions to higher-order constructs

Splice predictors are typically trained to recognize splice sites from sequence and are most often evaluated on wild-type sequences or single substitutions. Splicing epistasis poses a different task: predicting whether the splice outcome of a local double-variant sequence departs from the additive expectation of its two constituent variants acting alone (Figure 1A,B). We therefore evaluate each candidate pair in four sequence contexts: wild type, each single variant, and the joint double-variant sequence. For each context, four pretrained splice predictors — Pangolin, SpliceAI, Spliceformer, and OpenSpliceAI — produce per-position splice-site predictions, from which we compute an epistasis residual. The classifier is deliberately zero-shot: no engine is retrained, and no model parameter is tuned against the validation data. The formulation and full pipeline are described in Methods.

We first benchmarked the residual using two saturation-mutagenesis datasets that measure splicing across single, double, and higher-order variant constructs, followed by two clinical loci with experimentally resolved mechanisms. FAS exon 6 provides a near-complete library of single and paired substitutions in an alternatively spliced cassette exon, comprising 189 single-variant and 16,728 cis-double constructs [14], with inclusion scores calibrated to percent-spliced-in (PSI) using an RT-PCR reference set [13]. This dataset lets us evaluate two related tasks: predicting the double-mutant splice outcome itself, and predicting the harder epistatic residual after subtracting the additive expectation from the two single variants.

The joint double-mutant outcome is recovered with high accuracy. SpliceAI reaches a Pearson correlation of r = 0.61 with measured joint PSI across all double variants, and the remaining engines fall within a few points (Figure 2D). Recovering the residual is more demanding because it isolates only the non-additive component of the joint effect. Nevertheless, the predicted residual remains strongly and significantly correlated with the measured residual across all pairs (r = 0.25, P = 10⁻²³⁰; Figure 2E). This agreement increases to r = 0.47 when restricted to pairs for which both the assay and the engines register a residual exceeding 0.10 in magnitude, indicating that prediction improves when the non-additive signal is large. Accuracy also declines with increasing inter-variant distance (Figure 2H), consistent with the local nature of the splice-recognition window. Per-engine coefficients, the residual definition, and the distance analysis are provided in Methods.

**Figure 2.**
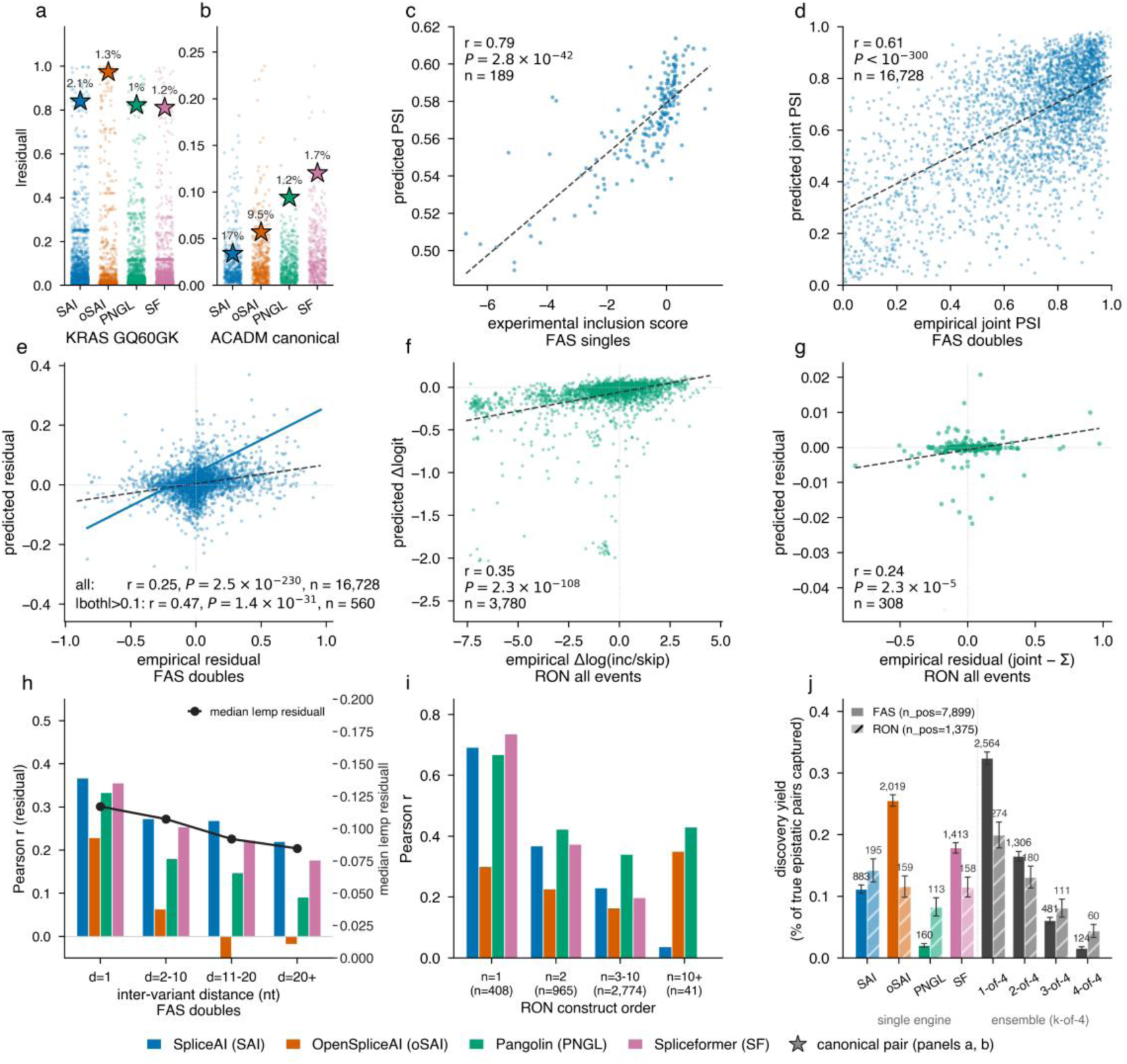
Cross-engine splicing-epistasis classifier calibrated on clinically resolved and mutagenesis-resolved benchmarks. **(A)** KRAS exon-3 splicing window — the canonical Q61K / G60G (GQ60GK) osimertinib-resistance pair [3], starred, ranked against all 1,350 within-window cis-double SNV pairs by per-engine |max_abs_residual|. Top-percentile rank annotated per engine. **(B)** ACADM clinical-neighborhood scan — the reported ACADM splicing-modifier pair (chr1:75733592 A>C | chr1:75733603 C>T), starred, ranked against 484 within-neighborhood cis-double SNV pairs per engine. Pangolin and Spliceformer isolate the pair cleanly while SpliceAI and OpenSpliceAI are an order of magnitude less selective. **(C)** FAS exon-6 single-variant calibration — SpliceAI mean intron percent-spliced-in (PSI) versus experimental inclusion score across 189 single-variant constructs [14]; score-to-PSI is a logistic transform fitted on a 26-construct RT-PCR reference set [13]. **(D)** FAS doubles joint-PSI accuracy — predicted vs measured joint PSI across 16,728 cis-double constructs; SpliceAI Pearson r = 0.61 (P < 10^−300^), shown as the representative engine. **(E)** FAS doubles residual accuracy — predicted vs empirical residual, restricted to the engine-flagged subset where both |empirical residual| > 0.10 and |*predicted residual*| > 0.10 *(n* = 560*), Pearson r* = 0.47*. **(F)** RON/MST1R exon-11 minigene — predicted vs measured* Δlog(*inc*/*skip*)*, pooled across 4,188 constructs [15]. **(G)** RON residual on engine-flagged subset — same axes as (E), restricted to engine-flagged constructs. **(H)** Per-engine residual Pearson r across FAS inter-variant distance bins. Engine calibration decays with distance. **(I)** Per-engine* Δlog(*inc*/*skip*) *Pearson r across RON construct-order bins. Engines hold at biologically realistic orders and degrade smoothly at higher construct complexity. **(J)** Discovery yield at* |*residual*| ≥ 0.10*, per single engine and per k-of-4 voting rule, on FAS doubles (n_pos_* = 7,899*; solid) and RON pooled (n_pos_* = 1,375*; hatched); 95% bootstrap CIs from 2,000 resamples. The 1-of-4 union captures more true positives than any single engine because each engine recovers a different subset. Tighter consensus rules trade yield for precision (Supplementary Figure S2)*.

The MST1R/RON exon-11 minigene library extends this benchmark to higher-order constructs [15]. The measured joint effect, expressed as Δlog inclusion-to-skipping, is recovered accurately overall (Figure 2F). Accuracy is highest for single and double variants and declines gradually with construct order, with Pangolin showing the smallest decline (Figure 2I). Because the cancer-genome scan below focuses on variant pairs, these results place clinical variant pairs within the regime of highest benchmark accuracy. For constructs in which constituent variants were individually measured and the additive null could be computed, the residual itself was also recovered, correlating with engine predictions at r = 0.24 (n = 308, P = 2 × 10⁻⁵; Figure 2G), comparable to the FAS residual benchmark.

The two saturation libraries primarily evaluate effects on canonical exon inclusion. We therefore next tested whether the residual also recovers experimentally resolved clinical mechanisms, including cryptic-site interactions. In KRAS, Q61K creates a cryptic donor splice site that truncates the transcript, preventing expression of the Q61K resistance protein. A synonymous G60G variant in cis suppresses this cryptic donor, restores canonical splicing, and permits full-length Q61K expression, conferring resistance to osimertinib [3]. Against a local null of all 1,350 possible double-SNV sequences in the KRAS exon-3 window, all four engines rank the G60G/Q61K pair in the top ∼1–2% and classify it as a cryptic rescue, matching the resolved mechanism (Figure 2A).

ACADM provides a complementary canonical-site rescue. In this locus, a synonymous exon-5 variant restores splicing that a flanking enhancer mutation would otherwise abolish [33]. Pangolin and Spliceformer recover the pair strongly, ranking it in the top 1.2% and 1.7%, respectively, whereas SpliceAI and OpenSpliceAI rank it lower, at 16.9% and 9.5% (Figure 2B). Thus, all four engines recover the KRAS cryptic rescue, but only Pangolin and Spliceformer strongly recover the ACADM canonical rescue. This locus dependence supports an ensemble strategy rather than reliance on any single splice predictor.

The splicing-epistasis residual is continuous, but genome-wide application requires a discrete per-pair call. We therefore use a single operating threshold: a pair is called splicing-epistatic when at least one of the four engines reports a per-site residual with magnitude ≥ 0.10. This threshold corresponds to a 10% absolute change in predicted splice usage, a scale detectable by RNA-seq and within each engine’s calibration range. Because the experimental labels are single-replicate and therefore incomplete, we emphasize recall and enrichment over absolute precision. At this operating point, the 1-of-4 ensemble recovers 32.5% of confirmed epistatic pairs in FAS and 19.9% in RON, with apparent precisions of 52% and 56%, exceeding the yield of any individual engine across the two libraries (Figure 2J; counts in Methods). Each engine recovers a partially distinct subset of confirmed positives, explaining why the union is more sensitive than any one engine alone.

The ≥0.10 threshold is an operational choice, not a biological boundary. When experimental and computational residual thresholds are swept in parallel, fold enrichment increases monotonically in both libraries (Methods; Supplementary Figure S2A,D), placing the chosen threshold on a continuous relationship between predicted and measured epistasis. The resulting classifier is incomplete rather than exhaustive: it recovers a minority of experimentally confirmed pairs, so the genome-wide catalog should be interpreted as a lower bound on detectable events under the current models, while individual 1-of-4 calls remain candidate predictions.

The residual is interpreted relative to the splice-site class being evaluated. At annotated canonical splice sites, a negative residual indicates deletion synergy, meaning that the double-variant sequence weakens the canonical site more than expected from the two single-variant effects, whereas a positive residual indicates deletion rescue, meaning that the double-variant sequence restores canonical-site usage relative to the additive expectation. At unannotated cryptic sites, the sign is reversed with respect to biological interpretation: a positive residual indicates cryptic synergy, meaning that the double-variant sequence activates a cryptic site beyond the additive expectation, whereas a negative residual indicates cryptic rescue, meaning that the double-variant sequence suppresses a cryptic site activated by one constituent variant. Thus, synergy and rescue are assigned from the residual together with the annotated or cryptic status of the affected site, rather than from residual sign alone.

### Splicing-epistatic combinations are depleted from healthy genomes and concentrate in ClinVar variants of conflicting interpretation

If splicing epistasis is functional, variant pairs that produce large non-additive splice effects should be less tolerated in healthy populations. Pair absence alone, however, is not evidence of selection: a pair may be rare because its constituent variants are individually rare, or because the joint state is selected against despite each variant being tolerated alone. We therefore tested whether high-residual variant combinations are depleted in the 1000 Genomes Project (1KG) while holding single-variant frequency and local sequence context fixed [34].

We first ran a matched-arms test on a 146-gene panel of TCGA cancer-splicing-relevant genes. Within 1KG, we constructed 14,321 observed pairs (both variants co-occur in ≥1 individual) and 14,321 matched unobserved pairs (both variants exist individually but never together), matched on gene, rarity, and inter-variant distance. Under the null, high-|residual| pairs should split 50/50 between arms; instead, only 35.2% of pairs with |residual| ≥ 0.10 fall in the observed arm (n = 91, *P* = 3.1 × 10⁻³, confirmed by paired and gene-clustered tests in Methods). The depletion survives allele-frequency parity (in both gnomAD and 1KG), splice-site-distance parity, and restriction to CDS-neutral pairs (Figure 3A) [35,36].

**Figure 3.**
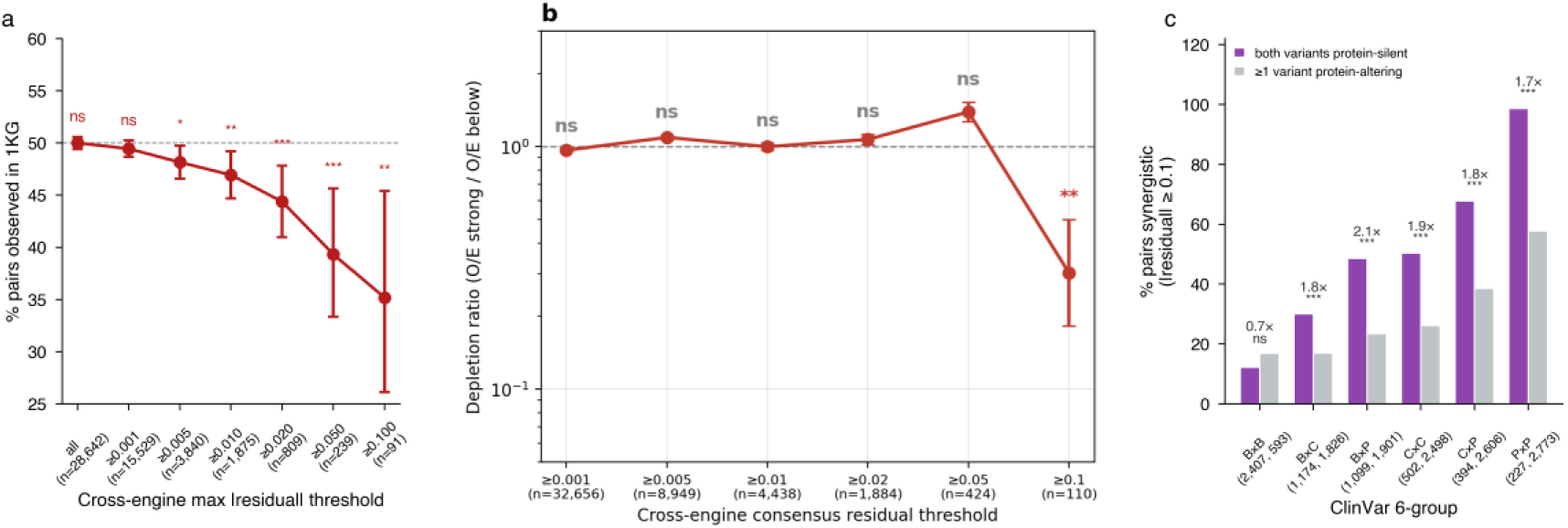
Population-genetic depletion of splicing-epistatic combinations and concentration among ClinVar variants of conflicting interpretation. **(A)** 1000 Genomes matched-arms depletion. Observed-arm fraction plotted against the cross-engine |residual| threshold τ for 14,321 observed and 14,321 matched unobserved pairs in the 146-gene cancer panel; the expected null is 50%. The fraction declines from 50.0% at τ = 0 to 35.2% at τ ≥ 0.10 (P = 3.1 × 10^−3^). Wilson 95% CIs shown. **(B)** Panel-free depletion. Depletion ratio (observed / marginally-expected joint carriers, strong vs below) across τ, for 88,369 1KG cis-pairs at inter-variant distance ≥ 30 nt in 1,746 protein-coding genes. Ratio < 1 indicates depletion of predicted-disruptive pairs beyond marginal-frequency expectation. At the operating threshold τ = 0.10 (2-of-4 engine consensus), n = 110 strong pairs, ratio = 0.30 [95% CI 0.19–0.49], P = 6 × 10^−3^. **(C)** ClinVar silent-pair synergy fold by pathogenicity stratum. An 18,000-pair ClinVar test set of putative-cis pairs ≤ 20 nt apart within ±10 nt of a splice site, 3,000 pairs in each of six pathogenicity strata (B = benign, C = conflicting, P = pathogenic). Bars show synergy call rate at |*residual*| ≥ 0.10 *for both-silent pairs relative to protein-altering pairs. Folds range* 1.7*–*2.1 × *across the five non-background strata; B×B inverts to* 0.7 ×*, the expected null*.

To generalize beyond a cancer panel, we repeated the test across 1,746 protein-coding genes (MANE-select, LOEUF < 0.85, ≥10 coding exons), enumerating 124,888 cis-pairs in 1KG (≥3 carriers per constituent, ≤100 nt apart, high-LD haplotype blocks excluded). Rather than matching pairs into two arms, we compared each pair’s observed number of joint carriers to what its two variants’ marginal frequencies would predict; individual-variant selection is absorbed in that expectation by construction (Methods). We restricted to pairs ≥30 nt apart to exclude clustered mutagenesis (88,369 pairs), and flagged as splicing-disruptive the 110 pairs called by at least two of the four engines at |residual| ≥ 0.10. Two-engine consensus rather than one-engine union was used because a single-engine call admits engine-specific false positives that erase the signal (1-of-4 union: ratio 0.92, *P* = 0.81); requiring cross-engine agreement recovers a smaller but consistent strong set. These 110 pairs co-occurred at 30% of the rate predicted by marginal frequency (95% CI 0.19–0.49; cluster-robust *P* = 6 × 10⁻³ conditioning on inter-variant distance, splice-site proximity, and gene constraint; stratified-matched permutation *P* = 0.007; Figure 3B). The depletion is stable across residual thresholds (0.10–0.12), distance cutoffs (25–50 nt), a per-gene jackknife across 95 contributing genes, and strengthens when the highest-carrier outliers are removed (Methods). Constituent allele-frequency distributions are indistinguishable between disruptive and neutral pairs, and the disruptive set is less enriched than neutral for CpG-prone substitutions, ruling out a mutation-rate hotspot explanation. Splitting disruptive pairs by direction, those predicted to *abolish* splicing are ∼2-fold more depleted than those predicted to *gain* splicing — a falsification consistent with selection acting specifically on splicing function.

The two designs, one panel-anchored and one panel-independent, both point in the same direction: variant pairs predicted to disrupt splicing are depleted in healthy genomes beyond what is explained by selection on the individual variants. Neither result on its own would be overwhelming, but they are two independent lines through the same conclusion, and their agreement is a stronger claim than either alone.

We next asked whether splicing epistasis is enriched among clinically difficult variants. If the consequence of a variant depends on its local splicing partner, then variants with conflicting clinical interpretations should be enriched for partner-dependent effects. We constructed an 18,000-pair ClinVar test set by drawing nearby ClinVar variant pairs separated by ≤20 nt and located within ±10 nt of an annotated splice site [37]. Pairs were sampled evenly across six pathogenicity strata: benign or likely benign by benign or likely benign (B×B), benign by conflicting (B×C), benign by pathogenic or likely pathogenic (B×P), conflicting by conflicting (C×C), conflicting by pathogenic (C×P), and pathogenic by pathogenic (P×P), with 3,000 pairs per stratum. Per-variant protein-effect annotations were assigned by VEP, and all pairs were scored with the four-engine pipeline [38].

Across every non-background pathogenicity stratum, protein-silent pairs were more likely to be classified as splicing-epistatic than pairs in which at least one variant altered protein sequence. At |residual| ≥ 0.10, silent pairs showed a 1.7- to 2.1-fold higher call rate than mixed or protein-altering pairs, with the strongest enrichments in strata containing conflicting or pathogenic variants: 1.8× in B×C, 1.9× in C×C, 2.1× in B×P, 1.8× in C×P, and 1.7× in P×P (Figure 3C). In contrast, the B×B background stratum inverted slightly, with silent pairs showing a 0.7× lower call rate than mixed pairs, consistent with benign variants lacking the same partner-dependent splicing signal. Among silent pairs flagged by the engines, synergy outnumbered rescue by roughly 4:1, indicating that most ClinVar silent epistatic calls are predicted to create or amplify splice disruption rather than restore wild-type splicing. Thus, the ClinVar variants that are hardest to classify are enriched for silent, partner-dependent splicing interactions, making splicing-context epistasis a candidate mechanism for a subset of conflicting silent-variant interpretations.

The practical output of this analysis is a candidate list for experimental follow-up. For each pair containing a variant of uncertain significance or a variant of conflicting interpretation, we record the partner variant, predicted event type, and residual direction. A VUS paired with a pathogenic variant in a synergistic call is flagged as candidate pathogenicity evidence, whereas a VUS paired with a benign variant in a rescue call is flagged as possible separation-of-function evidence. These are predictions for functional testing, not clinical reclassifications, but they reduce a large set of unresolved variants to partner-specific, experimentally checkable hypotheses (Supplementary Data S1).

Finally, we used the same logic to generate a candidate resource for splice-modulating therapeutic design. The KRAS osimertinib-resistance pair shows that a missense variant can activate a cryptic splice site, while a cis partner can restore canonical splicing and expose a therapeutically targetable splice pattern. We therefore asked how often analogous rescue partners occur near oncogenic missense variants. Among 767 ClinVar pathogenic or likely pathogenic missense variants in OncoKB oncogenes whose own SpliceAI prediction activates a cryptic site, we enumerated nearby candidate partners from TCGA, ClinVar, and 1000 Genomes and asked which partners restore canonical splicing [39]. This single-engine screen recovered the KRAS Q61 locus ab initio, including four rescue partners that are themselves ClinVar pathogenic [3], and identified 98 of 767 anchors across 51 genes with at least one high-confidence rescue partner, led by GATA2. Because these are SpliceAI-only predictions without experimental validation, we report them as a candidate resource for functional follow-up and splice-modulating design rather than as validated events (Supplementary Data S8).

Together, these analyses identify two independent signatures of functionality. In healthy genomes, large non-additive splicing interactions are depleted in a matched 1KG case-control design, independent of allele frequency, splice-site proximity, and protein-coding consequence. In ClinVar, predicted splicing-epistatic interactions concentrate among variants of conflicting interpretation, particularly in the protein-silent stratum where single-variant protein annotation is least informative. The framework therefore provides both a population-genetic test of joint intolerance and a per-pair resource for resolving clinically ambiguous variants.

### Engine-predicted splicing disruption tracks measured RNA-seq junction usage at TCGA putative-cis double carriers, not at single carriers at the same junctions

The four-engine pipeline produces a sequence-level prediction for every nearby double-SNV pair in TCGA. We next asked whether those predictions are reflected in TCGA-supplied STAR junction read counts. This validation is necessarily constrained to events that junction reads can measure directly: loss of usage at annotated canonical junctions. It therefore tests the deletion-synergy class specifically, rather than the full range of cryptic or rescue interactions.

To avoid selecting events because the engines call them, we designed the RNA-seq analysis to be engine-blind. We first identified pair-junctions where TCGA junction counts showed evidence of reduced canonical junction usage in patients carrying both variants. Only after defining this RNA-seq-defined junction-loss set did we ask whether engine-predicted splice disruption agreed with the measured direction and magnitude of junction usage. The key specificity test is whether the same predictions fail to track junction usage in patients carrying only one of the two variants at the same junctions.

TCGA junction-count data impose a severe bottleneck. The somatic catalog contains hundreds of thousands of nearby double-SNV pairs that the engines can score, but junction-level validation requires adequate coverage at the focal junction, enough matched non-carrier patients to define a within-cohort background, and, for the specificity test, enough single-variant carriers at the same junction. Additional noise comes from exome-based mutation calling, which misses many intronic partners outside captured targets; bulk RNA-seq, which dilutes tumor-specific splice changes with stromal and immune signal; tumor subclonality; and cancer-type-specific splicing baselines. We excluded patients carrying mutations in core spliceosome genes symmetrically from all arms and z-scored each carrier against a tier-matched within-cohort background to control for gene expression and cohort context.

The TCGA variants are not molecularly phased, so throughout this analysis we refer to double-variant carriers as putative-cis. This interpretation is supported by the allele-fraction structure of the RNA-seq-evaluable double-variant set. Among the double carriers used for the junction-loss analysis, the two constituent VAFs are almost perfectly correlated (Pearson r = 0.97; n = 1,977 pairs / 2,165 carrier observations), with a median absolute VAF difference of 0.006 and 96.7% of pairs falling within 0.10 VAF. These matched allele fractions indicate that the two variants usually arise from the same tumor-cell population, consistent with a shared local mutational event and a putative-cis local template, while leaving molecular phase formally unresolved.

For every candidate pair-junction, we computed site usage from TCGA-supplied STAR junction read counts as the fraction of gene-wide junction reads mapping to the focal junction. Each carrier was compared with a within-cohort non-carrier background matched on gene-wide junction coverage, with hard coverage floors of ≥5 reads at the focal junction and ≥20 reads gene-wide. Without using any engine prediction, a pair-junction was assigned to the RNA-seq-defined junction-loss set when putative-cis double-variant carriers showed reduced focal-junction usage relative to the matched background and, where single-variant carriers were available, lower usage than either single-variant arm. Pair-junctions that did not meet these empirical criteria were not used as positive RNA-seq validation cases. Because most rare variant pairs lack adequate single-variant carriers, this RNA-seq label should not be interpreted as empirical proof of non-additivity for every event. Instead, it defines junctions where the double-variant carrier state has a measurable junction-usage phenotype; the engine residual then tests whether that phenotype is predicted specifically by the two-variant sequence.

The RNA-seq funnel was steep. After requiring each constituent variant to have at least three carriers, the pair itself to have at least three carriers, and at least one pair carrier to have junction-count data, 14,802 unique recurrent pairs remained. Scanning annotated splice junctions within ±50 nt produced 204,988 candidate pair-junction tuples, of which 16,486 passed coverage filters. The engine-blind junction-count screen classified 2,012 pair-junctions as double-carrier junction-loss events and 126 as empirical rescue; the remaining pair-junctions lacked sufficient junction-count evidence to assign a direction. We focus the concordance analysis on the junction-loss set, where loss of canonical junction usage directly matches the measurable RNA-seq readout.

For each RNA-seq-defined junction-loss event, the engines predicted the change in canonical junction usage under the putative-cis double-variant sequence relative to reference. The headline predictor was VAF-adjusted predicted junction loss: the strongest predicted canonical-junction loss across the four engines, multiplied by min(VAF₁,VAF₂), a proxy for the fraction of tumor molecules carrying the double-variant sequence. Because both predicted junction loss and measured junction loss are negative quantities, stronger predicted loss should correlate positively with lower z-scored junction usage after VAF adjustment.

This is what we observe in putative-cis double-variant carriers. Across the 2,012 RNA-seq-defined junction-loss pair-junctions, VAF-adjusted predicted junction loss correlates with measured z-scored junction usage at r = +0.34 (n = 2,149 carrier-junction observations; Figure 4C). These observations are not independent, so significance is assessed using clustered summaries and resampling rather than the raw observation count. The estimate is stable when collapsed to one observation per patient (r = 0.34, P = 2.6 × 10⁻³²) or one observation per pair (r = 0.37), and a patient-level bootstrap gives a 95% confidence interval of 0.26–0.41. The Spearman coefficient is lower (ρ = 0.19), indicating that part of the Pearson signal is leverage-driven, but the monotone association remains positive.

**Figure 4.**
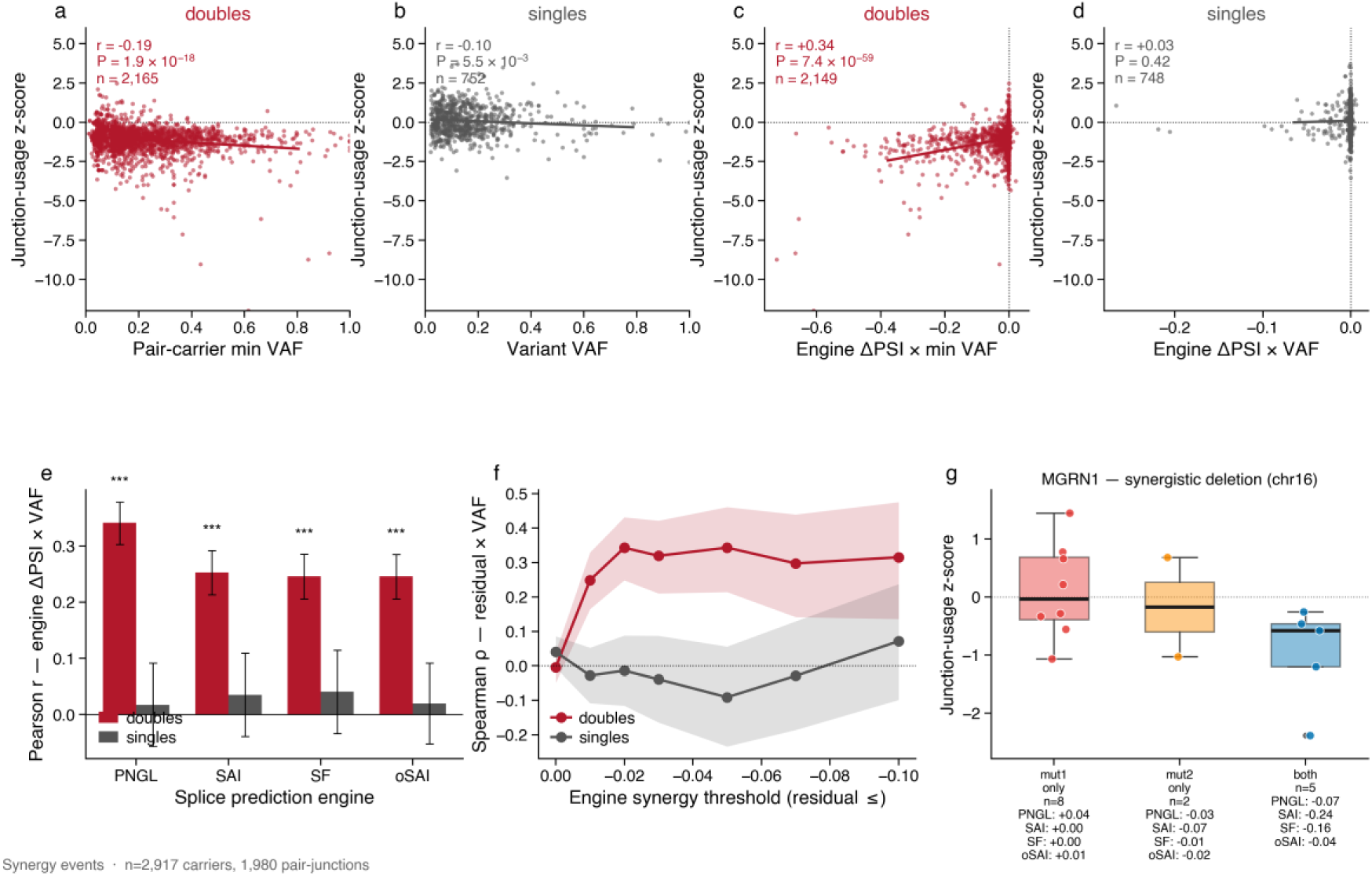
Engine-predicted splice disruption tracks measured RNA-seq junction usage at TCGA putative-cis double-variant carriers and only at doubles. All panels restricted to the 2,012 empirical-synergy pair-junctions called engine-blind from the TCGA RNA-seq screen. **(A)** Doubles arm — pair-carrier min(VAF_1_, VAF_2_) against z_usage_ at the focal junction. VAF alone is negatively correlated with z_usage_ (Pearson r = −0.19, n = 2,149), establishing that the multiplier in *(C) cannot trivially manufacture a positive correlation. (B) Singles arm — variant VAF against z_usage_ at the same pair-junctions, in patients heterozygous for only one of the pair’s two variants. (C) Doubles arm headline — cross-engine* Δ*PSI* × min(*VAF*_1_, *VAF*_2_) *against z_usage_. Pearson r* = +0.34*, n* = 2,149 *from 1,150 patients (Methods). (D) Singles arm matched control — cross-engine* Δ*PSI* × *VAF against z_usage_, same pair-junctions, same engines, same VAF distribution. Pearson r* = +0.03*, n* = 748*, P* = 0.42 *— statistically null. (E) Per-engine breakdown — doubles versus singles Pearson r for each of the four engines individually. All four replicate the doubles-strong / singles-null pattern. (F) Engine-synergy threshold sweep — Spearman ρ between cross-engine* Δ*PSI* × *VAF and z_usage_ as the synergy threshold τ is tightened from* 0 *down to* −0.10*. Doubles ρ rises monotonically; singles ρ stays at* ≈ 0 *across every threshold. (G) MGRN1 worked case — chr16:4652048 T*>*G | 4652050 A*>*G in four double-carriers across LUAD, LUSC, and SKCM, mean z_usage_* ≈ −3.5*σ below the matched within-cohort background; single-arm carriers at the same junction track baseline*.

**Figure 5.**
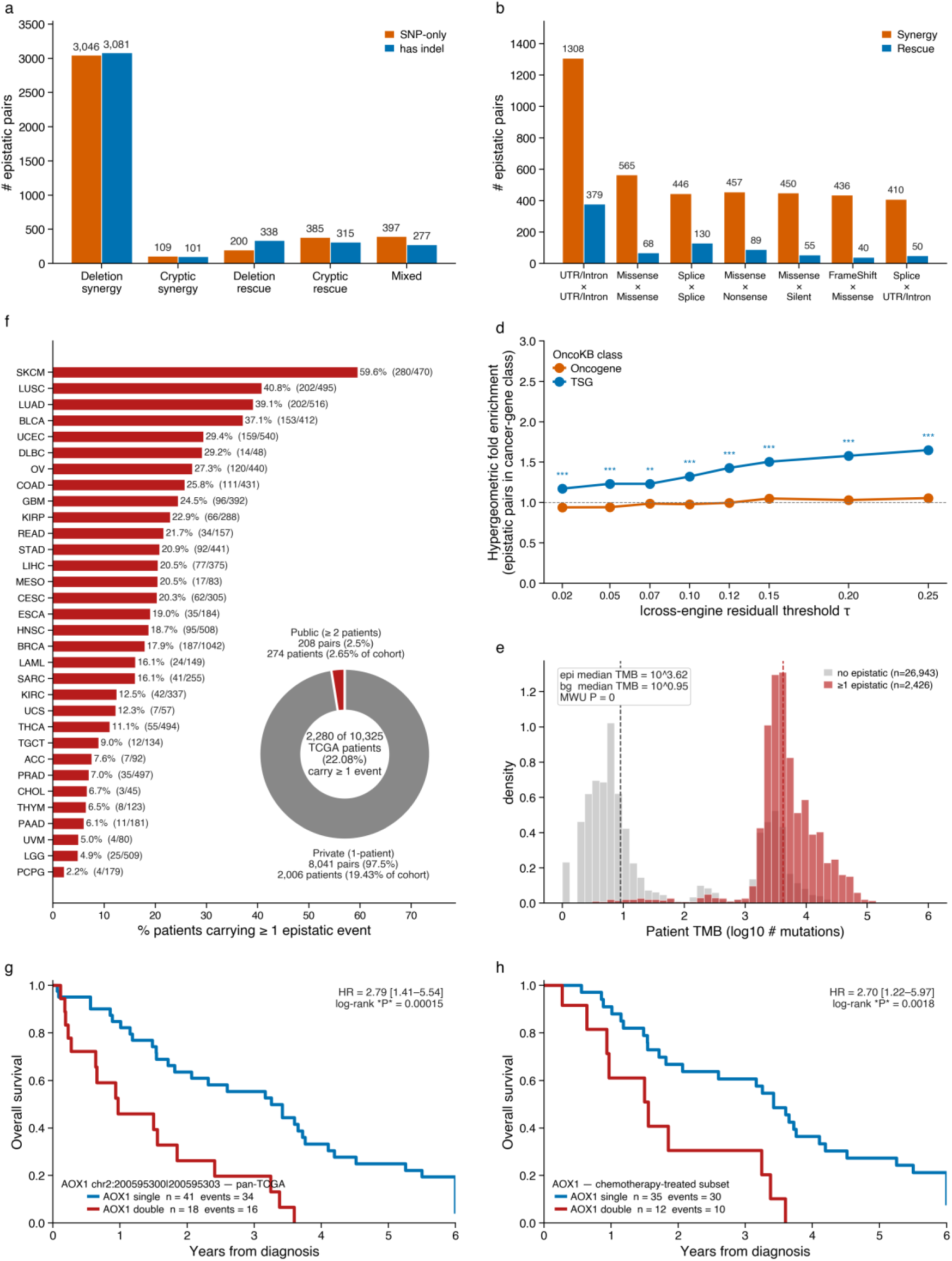
TCGA discovery scan of putative-cis double-variant splicing epistasis across 33 cancer types and an anchored AOX1 drug-response case. **(a)** Event counts per splicing-epistasis class (deletion synergy, cryptic synergy, deletion rescue, cryptic rescue, mixed), shown as grouped bars for SNP-only versus has-indel pairs on linear scale. Counts annotated above each bar. **(b)** Variant-class composition per event type. Grouped bars showing the top variant-class pair combinations (e.g. UTR/Intron, Missense, Splice, Nonsense, Silent) split by synergy versus rescue direction. **(d)** OncoKB cancer-gene enrichment as a function of |cross-engine *residual| threshold τ. Hypergeometric fold enrichment of epistatic pairs in oncogenes versus tumor-suppressor genes, plotted across τ* ∈ {0.02,0.05,0.075,0.10,0.125,0.15,0.20,0.25}*; significance per point indicated by stars (*, P* < 0.05*; **, P* < 10^−3^*; ***, P* < 10^−4^*). Dashed line at fold* = 1 *is the no-enrichment reference. (e) Per-patient TMB distribution for patients carrying* ≥ 1 *epistatic event versus patients with none. Densities; medians marked by dashed verticals; Mann–Whitney U P. (f) Per-cancer breakdown of epistasis catalog. Horizontal bars: percentage of patients in each of 33 TCGA cohorts carrying* ≥ 1 *epistatic event, with absolute carrier / cohort counts. Inset donut: private (single-patient) versus public (*≥ 2*-patient) split of the epistatic catalog, with the fraction of the TCGA-only PASS-filter clinical pool (N* = 10,325*) carrying* ≥ 1 *private event and* ≥ 1 *public event. (g) AOX1 pan-TCGA Kaplan–Meier — overall survival for AOX1 putative-cis double-variant carriers (chr2:200595300 | 200595303, n_double_* = 18 *with survival follow-up) versus AOX1 single-variant carriers (n_single_* = 41*). Cohort-stratified Cox proportional-hazards regression and Cox additionally adjusted for* log_10_*(TMB) and number of AOX1 mutations; HRs, 95 % CIs, and log-rank P in the annotation. (h) AOX1 chemotherapy-treated Kaplan–Meier — same arms as (g), restricted to patients receiving chemotherapy. Cohort-stratified Cox HR with 95 % CI and log-rank P shown. The putative-cis double-variant × cyclophosphamide drug-interaction test that yields HR* = 3.28 *[1.33, 8.06], P* = 0.0098 *is reported in the body text*.

The same prediction is null in single-variant carriers at the same junctions. Among patients carrying only one recorded constituent variant, VAF-adjusted predicted double-variant junction loss does not correlate with measured junction usage (Pearson r = +0.03, n = 748, P = 0.42; Figure 4D). Thus, the engine prediction agrees with junction-count data where the putative two-variant context is present, but not where only one constituent variant is observed. This comparison uses the same junctions, the same engine predictions, and the same RNA-seq measurement framework, isolating the difference between double-variant and single-variant carrier states.

The VAF term improves the expected dosage relationship but does not create the signal. On the same RNA-seq-defined junction-loss double carriers, min(VAF₁,VAF₂) alone correlates negatively with z-scored junction usage (Pearson r = −0.19), so a trivial VAF-only confound would point in the opposite direction. Engine-predicted ΔPSI without VAF adjustment already correlates with measured junction usage (r = +0.24), and VAF adjustment increases the correlation to r = +0.34. This is consistent with variant allele fraction acting as a dose modifier on a real sequence-level splice prediction rather than as the source of the association.

The result is not driven by a single splice predictor. Each engine individually shows the same double-versus-single asymmetry: in putative-cis double-variant carriers, per-engine correlations range from r = +0.25 to +0.34, with each P < 10⁻³⁰; in single-variant carriers, correlations range from r = +0.02 to +0.04, with each P > 0.05 (Figure 4E). The cross-engine result therefore does not depend on any one model.

The result also survives threshold and outcome-based sensitivity analyses. As the engine-synergy threshold is swept from unfiltered junctions to τ ≤ −0.10, the double-carrier Spearman correlation increases monotonically from approximately +0.16 to approximately +0.35, whereas the single-carrier correlation remains near zero at every threshold (Figure 4F). Because single carriers are evaluated at the same pre-screened junctions, the engine-blind RNA-seq screen cannot by itself introduce a doubles-only prediction signal. As a complementary outcome-based check, ranking pair-junctions by measured |shift_both| and recomputing the analysis on the top 500 sharpened the same asymmetry: double carriers showed r = +0.546, whereas single carriers showed r = −0.065.

A single locus illustrates both the signal and why aggregation is necessary. MGRN1 carries a putative-cis synergistic-deletion pair, chr16:4652048 T>G and chr16:4652050 A>G, observed in four double-variant carriers across LUAD, LUSC, and SKCM. These carriers show reduced focal-junction usage relative to the matched within-cohort background, with mean usage approximately 3.5 standard deviations below expectation, while single-variant carriers at the same junction track the baseline (Figure 4G). Yet even in this statistically supported example, the per-patient pattern is sparse and noisy, reflecting the limits of bulk tumor junction counts for any individual rare double-variant event. The value of the cohort-level test is therefore not that each locus is visually decisive on its own, but that the predicted double-carrier effect recurs across many such weak, noisy observations. MGRN1 illustrates the unit of evidence that the aggregate analysis combines.

Together, these analyses show that engine-predicted canonical splice disruption tracks measured STAR junction usage in TCGA putative-cis double-variant carriers, but not in single-variant carriers at the same junctions. The result is obtained from an engine-blind junction-count screen, is robust across engines and thresholds, and supports the deletion-synergy class in the noisy setting of bulk tumor RNA-seq, where individual rare events are usually interpretable only in aggregate. The strong VAF concordance between constituent variants supports the putative-cis model for the tested doubles, while molecular phase remains formally unresolved.

### Predicted splicing-epistatic events are common across TCGA, nominate genes outside standard driver scans, and suggest drug-response associations

We used several nested TCGA pair sets for different analyses. The broad discovery catalog contained all nearby somatic variant pairs separated by ≤100 nt within protein-coding genes and was used for descriptive discovery counts. The calibrated classifier analyses were performed on the SNV-only subset, because the splice-prediction engines are most reliable on substitutions. The RNA-seq concordance analysis used a still smaller recurrent, junction-evaluable subset requiring sufficient pair recurrence, carrier RNA-seq data, and STAR junction coverage. Finally, patient-level prevalence was computed in the clinically annotated TCGA subset. We report the relevant denominator with each analysis below.

In the broad TCGA discovery catalog, we enumerated 615,499 nearby somatic variant pairs across 17,653 genes and 11,070 patients in 33 cancer types. Because the splice-prediction engines are calibrated most reliably on substitutions, analyses that depend on per-pair classification, recurrence, gene enrichment, and event class use the SNV-only subset of 341,501 pairs across 17,496 genes.

Using the 1-of-4-engine rule at |residual| ≥ 0.10, the classifier nominates 8,249 candidate splicing-epistatic pairs, approximately 1.3% of the catalog. Of these, 6,337 are classified as synergistic, 1,238 as rescue, and 674 as mixed; in the SNV-only subset, the corresponding counts are 3,155, 585, and 397. Mixed calls indicate that more than one mechanistic family fires for the same pair. This can reflect a true multi-class effect, such as different splice sites affected in different directions, or disagreement among engines, because each family is called by a max-over-engines rule. Synergistic events outnumber rescue events by roughly 5:1, indicating that the KRAS-like configuration, in which one variant restores splicing disrupted by another, is a minority mode. More often, a nearby tumor variant pair is predicted to create or amplify a splice defect.

Because the 1-of-4 catalog prioritizes sensitivity, individual calls should not all be treated as high-confidence events. We therefore use the broad catalog for aggregate analyses, where false positives should dilute group differences rather than create them, and reserve a more stringent subset for single-pair case studies. In that stringent subset, all four engines independently flag the pair as epistatic at |residual| ≥ 0.10, although they need not agree on the same site, direction, or mechanistic class. This all-engine requirement yields 960 pairs and concentrates confidence that the local sequence carries a non-additive splice signal.

The putative-cis interpretation is supported by constituent-variant allele fractions. Across classified splicing-epistatic pairs, the two variants have tightly matched VAFs (Pearson *r* = 0.94; 94% of pairs within |ΔVAF| ≤ 0.10), tighter than the non-epistatic SNP background at the same locus scale. VAF concordance is highest for rescue calls and remains high for synergy calls (Methods). These matched allele fractions support the interpretation that most classified pairs arise in the same tumor-cell population and are consistent with a putative-cis local template, while molecular phase remains formally unresolved.

Compared with the 1KG matched-arms pool described above, splicing-epistatic calls are strongly enriched in TCGA. This comparison is descriptive rather than a per-pair matched TCGA-vs-1KG design: the 1KG side consists of the 28,642-pair matched-arms pool, whereas the TCGA side consists of somatic cancer-panel pairs. Within that comparison, TCGA pairs show a much higher splicing-epistasis fraction than 1KG pairs (odds ratio 10.25, P = 7 × 10⁻¹⁸⁵), the inverse of the depletion observed in healthy genomes. The enrichment is not explained solely by mutation supply. Even when TCGA is restricted to patients in the lowest tumor-mutation-burden tertile, somatic pairs remain enriched over the 1KG pool (odds ratio 17.55, P = 7 × 10⁻³²), indicating that the signal is not confined to hypermutated tumors.

Many events occur at very short distances, where adjacent SNVs may reflect a single local mutational event rather than two independent mutations. This does not invalidate the sequence-level splice prediction: the spliceosome reads the resulting local template regardless of mutational origin. It does, however, matter for interpreting recurrence, rescue, and same-event artifacts. We therefore examined distance-stratified signatures of shared mutational origin. Constituent-variant VAF concordance is strongest at the shortest distances, with 95% of 1–2 nt pairs showing |ΔVAF| ≤ 0.05, and falls to 47% for pairs 51–100 nt apart. COSMIC dinucleotide-substitution context shows the same pattern: 32% of 1–2 nt pairs match a DBS dinucleotide signature, compared with none beyond that distance [27]. Carrier independence also rises with distance, with the singleton-to-joint ratio increasing from 0.75 at 1–2 nt to 4.10 at 51–100 nt. Finally, excluding all pairs ≤2 nt apart reduces the synergistic catalog by only 30% but the rescue catalog by 70%; for this reason, rescue claims are restricted by default to pairs separated by ≥3 nt. Together, these analyses show that very close pairs are often consistent with shared mutational origin, but the synergistic catalog is not explained by adjacent doublet events alone.

The catalog has three additional properties. First, most events occur outside the invariant splice dinucleotide: only 15% carry a variant at the canonical ±2 positions, whereas 85% lie in the surrounding splicing-regulatory sequence. Second, the events span diverse annotation classes rather than a single “silent plus coding” pattern; common combinations include intron × intron, splice-region × splice-region, and missense × missense pairs. Third, the events are overwhelmingly private at the sequence level. Among synergistic pairs, 98.7% are seen in only one patient, as are 98.4% of rescue pairs, compared with 95.2% of background pairs. Thus, most events are invisible to cohort-frequency methods that require recurrence of the same variant pair.

Despite this sequence-level privacy, the events recur at the patient and splice-junction levels. Under the 1-of-4 rule, 2,280 clinically annotated TCGA patients carry at least one candidate splicing-epistatic pair, representing 22.1% of 10,325 patients. The distribution is heavy-tailed: 525 carriers have three or more events. Per-cancer-type rates span roughly threefold and track mutagenic exposures, led by melanoma (SKCM, 59.6%), lung squamous carcinoma (LUSC, 40.8%), lung adenocarcinoma (LUAD, 39.1%), and bladder cancer (BLCA, 37.1%). The stringent all-engine subset preserves this ordering while identifying 4.5% of the cohort. Carrier rate does not simply follow mutation burden. On a log-log scale, the per-patient splicing-epistasis rate grows approximately linearly with TMB, with slope near 1, rather than as the TMB² expected under a random pair-combinatorics null. Thus, high mutation burden increases opportunity, but it does not alone explain which tumors carry predicted splicing-epistatic events.

The affected genes are not simply the genes recovered by driver-mutation scans. A per-gene enrichment test identifies RSF1, RYR3, MIER3, and MOV10L1 for synergy, and SLC35F5, ADAM18, and RNF17 for rescue; none are listed OncoKB driver genes [39]. Among cancer genes that are hit, splicing-epistatic pairs favor tumor suppressors over oncogenes (odds ratio 1.41, P = 3.5 × 10⁻⁴), consistent with disruptive splicing epistasis contributing more naturally to loss-of-function than to gain-of-function mechanisms.

The stronger recurrence signal appears not at the variant-pair level, but at the splice-junction level. In 54 genes, at least half of all splicing-epistatic pairs converge on a single splice junction, meaning that different private variant pairs in different patients are predicted to reach the same downstream splice consequence. Thirteen of these genes are established cancer or splicing-machinery genes. Re-keying the catalog by individual junction rather than by variant identity resolves the pattern into 23 hotspot splice sites, each hit by at least five independent private putative-cis doubles (Supplementary Data S7, S9). The per-gene enrichment and junction-convergence analyses are therefore two views of the same signal, and the per-gene statistics should be read as descriptive rather than independent formal tests.

These cohort-scale patterns nominate specific events for closer examination. Because any individual prediction can be noisy, the three case studies below each add an orthogonal line of evidence: a drug-response interaction, convergence on a canonical tumor-suppressor splice consequence, or patient RNA-seq support.

### AOX1: a recurrent putative-cis double variant is associated with altered outcome after cyclophosphamide exposure

Aldehyde Oxidase 1 (AOX1) is a redox enzyme implicated as a tumor suppressor in several solid cancers and as a metabolizer of cyclophosphamide and other oncology drugs [40,41]. We identified a recurrent putative-cis double variant in AOX1, C44W + G45G, separated by 3 nt in exon 3, in 19 patients across multiple cohorts; 18 have survival follow-up. Individually, the two variants modestly affect nearby splice signals, with C44W slightly weakening the intron-2 acceptor and G45G the intron-3 donor. Together, Spliceformer and OpenSpliceAI call deletion synergy at the exon-3 acceptor, predicting a frameshifted transcript and an NMD-bound truncation [42].

We tested whether this predicted AOX1 loss modified clinical outcome among patients recorded as having received cyclophosphamide. In a cohort-stratified Cox model with carrier status, drug exposure, and a carrier × drug interaction term, the interaction is significant: the survival association of cyclophosphamide is attenuated in double-variant carriers (interaction HR = 3.28, 95% CI [1.33, 8.06], P = 0.0098). TCGA treatment annotations lack timing, dose, line of therapy, and indication, so this result should be interpreted as hypothesis-generating rather than causal. The model absorbs cancer type by cohort stratification but does not adjust for age, stage, or treatment context, and the carrier-by-drug estimate is powered by only a few dozen exposed carriers. The signal is specific relative to the other AOX1-substrate drugs tested individually—vincristine, temozolomide, fluorouracil, and BCNU/CCNU—which are non-significant. Although the pooled “any AOX1 substrate” term is nominally significant (HR = 1.57, P = 0.045), that signal is carried by cyclophosphamide within the pool. Thus, AOX1 provides an example in which a joint splice prediction in a non-driver gene is associated with altered outcome after a relevant chemotherapy exposure.

Neither constituent AOX1 variant is flagged as pathogenic by single-variant tools, and AOX1 is not a listed driver gene. The signal is therefore invisible to standard single-variant pathogenicity scoring and driver panels, but recoverable from the predicted joint splice effect.

### TP53: private putative-cis double variants converge on exon-5 disruption

TP53 illustrates the convergence principle in a canonical cancer gene. We identified 16 splicing-epistatic putative-cis double variants in 17 different TCGA patients across ten cancer types: HNSC, LUSC, UCEC, BLCA, LGG, SKCM, BRCA, GBM, LUAD, and READ. The 16 pairs use different sequence positions across the gene, making them private at the variant level, but they converge on the same predicted consequence. Two target the splice acceptor at chr17:7674971 and two target the splice donor at chr17:7674859 within ten nucleotides, and a further two pairs land within the exon-5 splice region without hitting either canonical junction directly. Together, six of the 16 pairs converge on the exon-5 splice machinery. These two splice sites bracket TP53 exon 5, a DNA-binding-domain exon, and disruption of either junction is predicted to produce exon-5 skipping, frameshift, NMD-bound truncation, and p53 loss of function.

The constituent variants span diverse annotations: 7 missense, 7 splice-region, 5 nonsense, 3 splice-site, 3 silent, 3 intronic, 3 frame-shift deletion, and 1 frame-shift insertion across the 32 constituent variants in the 16 pairs. Pair distances range from 1 to 94 nt, with a median of 4 nt and four pairs separated by more than 10 nt, beyond the strongest same-event regime. Constituent VAFs are concordant within pairs, with median carrier VAF around 0.30 and several pairs at 0.55–0.65, supporting the putative-cis model used throughout the TCGA analysis.

This pattern is invisible to driver-gene recurrence tests at the level of individual variant identity: no two patients share the same pair, and the constituent variants are individually rare or absent. It is visible only after re-keying from sequence identity to predicted splice consequence. Splice-derived TP53 isoforms and truncating splice mutations have been characterized previously, and these 16 convergent double variants nominate a sequence-derivable route to the same loss-of-function state [43–46].

Direct RNA-seq validation of this convergence is limited by TCGA coverage. Only a few of the 16 double-variant carriers have RNA-seq at the focal exon-5 target, and the exon-5 sub-test is underpowered (a directionally consistent trend at the 3′ canonical flank does not reach significance after coverage filtering). This is the same coverage limitation that motivates the aggregate RNA-seq analysis above: private putative-cis double variants are precisely the events least likely to have enough individual RNA-seq carriers for locus-level validation. Re-keyed from variant identity to splice consequence, however, the 16 private TP53 substrates resolve into a recurrent predicted loss-of-function event.

### INPP5J: RNA-seq supports loss of an AKT-pathway suppressor through a double-variant splice effect

INPP5J encodes an inositol polyphosphate 5-phosphatase that negatively regulates PI3K/AKT signaling, and the related INPP5B has been associated with poor prognosis in lung adenocarcinoma [47,48]. A putative-cis double variant, E744G + V745G, separated by 3 nt in exon 10, appears in 13 total carriers and in 7 patients with RNA-seq across BRCA, UCEC, and LIHC. The two variants are nonsynonymous substitutions in a poorly conserved region and show little individual splice-prediction effect. Together, SpliceAI and OpenSpliceAI call deletion synergy at the exon-10 acceptor, predicting exon-10 skipping.

TCGA STAR junction counts support the predicted direction. Intron-10 acceptor usage is reduced in double-variant carriers relative to cohort-matched background (one-sided Mann-Whitney P = 0.023, n_double = 7 versus n_background = 1,003). The single-variant arms are weaker and inconsistent: one constituent variant shows no significant effect (n = 8, P = 0.28), while the other shows a nominally significant but smaller signal (n = 5, P = 0.036). These small-arm tests do not survive a stringent multiple-testing interpretation, but the pattern is strongest in the double-variant state, matching the engine prediction. The predicted exon-10 skip frameshifts the transcript and truncates the SKICH domain required for membrane localization, nominating loss of function in a PI3K/AKT suppressor that single-variant pathogenicity tools do not flag.

The three cases show the same class of event from complementary angles. AOX1 links a joint splice prediction in a non-driver gene to a hypothesis-generating drug-response interaction. TP53 shows that private sequence-level events can converge on a canonical tumor-suppressor splice consequence. INPP5J provides patient RNA-seq support for a predicted double-variant splice loss in a pathway suppressor. What ties them to the cohort-scale results is that none is naturally recovered by counting recurrence of a single variant pair or by interpreting either constituent variant alone. Each is a property of the two variants together, recoverable from local sequence, and each points to a splice consequence that may be experimentally tested and, in principle, modulated.

## DISCUSSION

Cancer genomes are usually interpreted by asking what each variant does on its own. This study shows that, for splicing, that unit of interpretation is sometimes too small. Two nearby variants can create a local sequence state whose splice consequence is not predicted by either variant alone. We describe a sequence-based framework for detecting these non-additive splice effects, classifying their mechanism, and applying the resulting residual across population, clinical, and tumor cohorts. The resulting catalog nominates candidate splicing-epistatic pairs in roughly one fifth of clinically annotated TCGA tumors. Most exact pairs are private to individual patients, yet many converge on the same splice junctions, genes, and clinical contexts. The central contribution is therefore not only a catalog, but a way to make a previously hidden class of cancer variation searchable from a single genome.

Several independent observations argue that these predictions capture biology rather than model artifact. In healthy genomes, pairs with large absolute splicing-epistasis residuals are depleted after matching constituent allele frequency, gene, and inter-variant distance, consistent with selection against strong non-additive splice effects. In ClinVar, predicted splicing-epistatic interactions concentrate among variants of conflicting interpretation, especially in protein-silent pairs where single-variant protein annotation is least informative. In TCGA STAR junction counts, predicted canonical splice disruption tracks measured junction loss in putative-cis double-variant carriers, but not in single-variant carriers at the same junctions. At the catalog level, private sequence events converge at recurrent splice consequences, including TP53 exon-5 disruption. These are different axes of evidence — population depletion, clinical enrichment, transcriptomic concordance, and mechanistic convergence — and they all point to the same conclusion: nearby variant pairs can carry splice effects that are missed when variants are interpreted independently.

The case studies illustrate the range of consequences. AOX1 links a joint splice prediction in a non-driver gene to a hypothesis-generating drug-response interaction with cyclophosphamide, an AOX1-metabolized chemotherapy. TP53 shows how many private two-variant sequences can converge on a canonical tumor-suppressor loss-of-function mechanism. INPP5J provides patient junction-count support for a predicted double-variant splice loss in a PI3K/AKT pathway suppressor. The previously characterized KRAS osimertinib-resistance pair provides the clearest experimental precedent: a missense variant creates a cryptic splice defect that prevents expression of the resistance protein, while a synonymous partner restores canonical splicing and makes the resistance allele penetrant. Together, these examples show that splicing epistasis can alter drug response, expose tumor-suppressor loss, and explain why variants that appear benign, synonymous, or weak in isolation may become consequential in the sequence context in which the spliceosome reads them.

This is a different discovery regime from recurrence-based interaction analysis. Existing selection frameworks are powerful when the question is whether combinations of driver events recur across tumors more often than expected.

The events described here have the opposite structure. They are usually private as exact variant pairs, often local to splice-regulatory sequence, and frequently involve synonymous, intronic, or splice-region variants that protein-centric methods exclude or treat as neutral. Saturation-mutagenesis and minigene assays can measure such interactions directly, but only at limited numbers of loci. Splicing epistasis therefore sits between two established approaches: too private for cohort-frequency discovery, yet too numerous for locus-by-locus experimentation. A sequence-based residual fills that gap by asking a mechanistic question directly: what does this local two-variant template do to the splice signal?

The catalog should be read as a lower bound on the space of detectable events accessible to current models and exome-era cancer genomics, not as a complete or individually validated enumeration. TCGA was not designed to exhaustively measure local regulatory epistasis. Exome capture favors coding sequence and splice-proximal intervals, leaving deep intronic branch points, intronic enhancers and silencers, UTRs, promoters, repetitive regions, and poorly mappable sequence largely unobserved. Somatic calls are shaped by tumor purity, coverage, mappability, clonality, and variant-calling filters. Bulk short-read RNA-seq captures only sufficiently expressed and covered junctions, dilutes tumor-specific splice changes with stromal and immune signal, and often cannot resolve allele-specific isoforms or cell populations. TCGA treatment annotations lack timing, dose, line of therapy, and indication, so clinical associations such as AOX1 should be treated as hypothesis-generating rather than causal. These biases mean that the events most visible here are not necessarily the most important ones; they are the subset accessible through exome-era cancer genomics.

The model itself has corresponding limits. It assumes that the nearby variants form a local template, while TCGA short-read sequencing does not molecularly phase most pairs. Constituent-variant VAF concordance strongly supports a shared tumor-cell population for the classified pairs and is consistent with putative-cis configuration, but formal phase remains unresolved. The framework scores splice-signal changes relative to transcript annotations rather than complete isoform outcomes, and splice predictors differ in calibration, inductive bias, and performance across loci. The 1-of-4 catalog therefore prioritizes sensitivity and inevitably contains false positives, while the stringent all-engine subset sacrifices sensitivity for confidence. False negatives are also expected, particularly for events involving deep intronic sequence, long-range regulatory context, tissue-specific splicing factors, RNA structure, or isoform choices not captured by the models. Whole-genome sequencing, molecular phasing, long-read and single-cell transcriptomics, and paired tumor-normal haplotypes should expand the accessible search space and make the estimates sharper.

Although this study focuses on splicing, the conceptual problem is broader. Many biological machines read local molecular context rather than isolated variants. Nearby variants may jointly alter transcription-factor binding, chromatin regulation, RNA-binding protein occupancy, polyadenylation, mRNA stability, translation, protein folding, or drug binding in ways neither variant produces alone. Splicing is a tractable entry point because splice-site usage can be predicted from sequence at base resolution and validated against junction reads, but the same logic should apply wherever two changes jointly modify the substrate seen by a molecular reader. Precision oncology will therefore require more than increasingly complete lists of variants. It will require models that infer the joint molecular states those variants create.

The immediate value of this work is to turn that principle into testable predictions. Each event specifies a pair of variants, a target splice site, a predicted direction of change, and a transcript-level consequence. These predictions can be tested by minigene assays, allele-specific RNA-seq, long-read transcriptomics, perturbation experiments, or targeted splice modulation. The ranked candidate pairs, ClinVar partner-dependent calls, and convergent hotspot junctions provide starting points for experimental follow-up. Some events nominate biomarkers or mechanisms of loss-of-function; others may be therapeutically actionable. Because a splicing-epistatic event is defined by a specific local sequence context, its transcript product can be unusually tumor-specific, a property suited to splice-modulating modalities such as antisense oligonucleotides. The most tractable therapeutic cases may be those in which an oncogenic or resistance-associated splice pattern can be disrupted, while restoring lost tumor-suppressor function remains harder. Both classes matter: one points toward intervention, the other toward mechanism, stratification, and hidden routes to cancer-gene inactivation.

The broader implication is that cancer variation is not exhausted by the effects of individual mutations. Nearby variants can form local sequence states with consequences that neither variant produces alone. In this study, the molecular reader is the spliceosome; in other settings, it may be a transcription factor, an RNA-binding protein, a translation complex, a folding landscape, or a drug-binding pocket. Such states are rare as exact sequences, but recurrent as mechanisms: private pairs can converge on the same junction, the same transcript disruption, the same pathway lesion, or the same clinical vulnerability. Splicing epistasis provides one concrete, sequence-derivable example of this future, and a framework for discovering variant interactions that recurrence-based methods are structurally unable to see.

## MATERIALS AND METHODS

### Cross-engine splicing-epistasis framework

Unless otherwise stated, candidate pairs were restricted to variants separated by ≤ 100 nt within the same protein-coding gene. Because the population and tumor datasets used here do not provide molecular phase for most nearby variant pairs, we refer to double-variant states as putative-cis rather than confirmed cis. This term indicates that the two variants are close enough to fall within the same local splice-recognition window and, in tumors, often have concordant variant allele fractions consistent with a shared tumor-cell population. Putative-cis status therefore defines the sequence context tested by the model, while molecular phase remains unresolved unless explicitly stated.

We used four splice-prediction engines through the Oncosplice framework [29]: Pangolin [30], SpliceAI [12], Spliceformer [31] and OpenSpliceAI [32]. For each nearby double-variant pair, each engine was queried on four sequence contexts: reference, variant 1 alone, variant 2 alone and the joint double-variant sequence. Each engine returned per-nucleotide donor and acceptor probabilities.

For each splice-site position p, we denote the predicted splice-site probability in the four contexts as psi_ref, psi_mut1, psi_mut2 and psi_both. The additive expectation is the splice probability expected if the two single-variant effects add linearly: psi_expected = psi_ref + (psi_mut1 − psi_ref) + (psi_mut2 − psi_ref). The splicing-epistasis residual is psi_residual = psi_both − psi_expected = psi_both − psi_mut1 − psi_mut2 + psi_ref. Equivalently, when single-variant effects are represented as predicted drops from reference, drop_mut1 = psi_ref − psi_mut1 and drop_mut2 = psi_ref − psi_mut2, the additive null is psi_ref − drop_mut1 − drop_mut2, and the residual is psi_both - psi_expected.

For each engine, we retained the residual at each donor and acceptor position in the local recognition window, the maximum absolute residual across eligible sites, and the signed double-variant predicted change at candidate canonical junctions used for RNA-seq concordance analyses. The sign of the residual was interpreted relative to the site class and event family: loss of an annotated site defined deletion synergy, gain of an unannotated site defined cryptic synergy, restoration of an annotated site defined deletion rescue, and suppression of an unannotated site defined cryptic rescue.

Cross-engine aggregation was pre-specified within each event family. For deletion synergy and cryptic rescue, we used the most negative eligible residual across engines. For deletion rescue and cryptic synergy, we used the most positive eligible residual across engines. For RNA-seq concordance at annotated canonical junctions, we used the most negative predicted double-variant junction change across engines, corresponding to the engine that predicted the strongest canonical splice-site loss. These directional aggregations were chosen before testing and were not selected by post hoc maximization of correlation with RNA-seq.

A pair was classified by applying the residual threshold within each event family. For annotated canonical sites, deletion synergy required an eligible residual ≤ −0.10, whereas deletion rescue required an eligible residual ≥ +0.10. For unannotated cryptic sites, cryptic synergy required an eligible residual ≥ +0.10, whereas cryptic rescue required an eligible residual ≤ −0.10. A pair was called synergistic if it satisfied either deletion-synergy or cryptic-synergy criteria, and rescue if it satisfied either deletion-rescue or cryptic-rescue criteria. Pairs satisfying more than one event-family criterion were labeled mixed. These thresholds correspond to a 10% absolute splice-probability deviation from the additive null. At the per-site level, calls were assigned to one of four mechanistic families: deletion synergy, cryptic synergy, deletion rescue or cryptic rescue.

Deletion synergy denotes loss of an annotated canonical site beyond the additive expectation; cryptic synergy denotes gain of an unannotated cryptic site; deletion rescue denotes restoration of an annotated canonical site; and cryptic rescue denotes suppression of a cryptic site. A pair was labelled mixed when more than one mechanistic family fired. Mixed calls can therefore reflect either true multi-site or multi-directional effects, or disagreement among engines, because each family is evaluated by a max-over-engines rule.

To reduce noise from poorly calibrated sites, per-site classification was allowed only when the engine’s reference prediction was consistent with the site annotation. Annotated splice sites required psi_ref ≥ 0.50; unannotated candidate cryptic sites required psi_ref ≤ 0.05. Site-state rules used psi ≥ 0.50 to denote a present splice site and psi ≤ 0.05 to denote an absent splice site. Rescue calls additionally used a near-wild-type tolerance of 0.20, separately from the 0.10 residual cutoff.

For rescue calls, we applied an additive-null saturation filter. When two single-variant drops jointly push the additive expectation below the physical lower bound of splice probability, the predicted additive PSI becomes negative while the joint prediction is bounded at zero, biasing the residual positive by construction. To remove these artefactual rescue calls, rescue was retained only when the additive expectation was non-negative in both Pangolin and SpliceAI. This filter removes a small fraction of all candidate pairs but a substantial fraction of raw rescue calls, and does not affect synergy classification.

Primary calibrated analyses were performed on SNV-only pairs, because the splice-prediction engines are better calibrated on substitutions than on indels and because indels can produce large local disruptions whose interpretation is less comparable to single-nucleotide perturbations. Where explicitly stated, descriptive discovery counts were also reported for the full catalog including indels.

### Mutagenesis-resolved and clinically resolved validation

We evaluated the residual on two saturation-mutagenesis datasets and two clinically resolved loci. The FAS exon-6 library contributed 189 single-nucleotide constructs and 16,728 double-mutant constructs with measured exon-inclusion scores [14]. Inclusion scores were calibrated to PSI using a logistic transform fitted on a 26-construct RT-PCR reference set [13]. For each double mutant, the empirical joint PSI was computed from the joint score, and the empirical residual was computed as the empirical joint PSI minus the PSI expected from the additive single-mutant score.

The MST1R/RON exon-11 minigene library contributed 4,188 constructs across orders n = 1 (408), n = 2 (965), n = 3–10 (2,774) and n > 10 (41) [15]. The experimental readout was Δlog(inc/skip), pooled across HEK293T, MCF7-control and MCF7-knockdown conditions. The discovery-yield analysis used the 3,780 constructs of order ≥ 2, which carry a joint-effect truth label. Where constituent variants were individually measured and the additive null was computable, empirical residuals were compared with engine residuals.

The KRAS benchmark was constructed by in silico enumeration of all 1,350 double-SNV pairs within the KRAS exon-3 splicing window containing the experimentally characterized G60G/Q61K osimertinib-resistance pair [3]. The ACADM benchmark similarly enumerated 484 double-SNV pairs in the clinical neighbourhood surrounding the reported splicing-modifier pair chr1:75733592 A>C and chr1:75733603 C>T.

For each mutagenesis dataset and engine, we computed Pearson correlations between predicted and empirical joint effects and between predicted and empirical residuals. Residual correlations were computed both across all eligible pairs and within the engine-flagged subset for which both the empirical and predicted residual magnitudes exceeded 0.10. For FAS, residual accuracy was also stratified by inter-variant distance using bins d = 1, d = 2–10, d = 11–20 and d > 20 nt. For MST1R/RON, prediction accuracy was stratified by construct order using bins n = 1, n = 2, n = 3–10 and n > 10. For KRAS and ACADM, each benchmark pair was ranked against the corresponding local enumeration by per-engine maximum absolute residual, and top-percentile rank was reported.

For ensemble discovery-yield analysis, a pair was engine-positive when |residual| ≥ 0.10. In FAS, a pair was experimentally positive when |empirical residual| ≥ 0.10. In MST1R/RON, where the experimental scale is Δlog(inc/skip), a construct was experimentally positive when |Δlog(inc/skip)| ≥ 1.0. The ensemble was evaluated zero-shot: no engine was retrained, fine-tuned or threshold-optimized against either benchmark. For each engine alone and for each k-of-4 voting rule, where a pair is positive if at least k of four engines individually call it positive, we reported recall, precision, fold enrichment over the truth-label base rate and a hypergeometric enrichment *P* value. Bootstrap 95% confidence intervals were computed from 2,000 resamples.

At |residual| ≥ 0.10, the 1-of-4 ensemble recovered 2,564 of 7,899 FAS truth-positive pairs (32.5% recall; 52.4% precision; 1.11-fold enrichment; *P* = 6.5 × 10⁻¹⁸) and 274 of 1,375 MST1R/RON truth-positive constructs (19.9% recall; 56.0% precision; 1.54-fold enrichment; *P* = 1.7 × 10⁻²¹). A size-matched random-classifier control returned the expected baseline fold enrichment of approximately 1.0 on both benchmarks. Operating-point robustness was evaluated across k ∈ {1, 2, 3, 4} and residual thresholds θ ∈ {0.05, 0.075, 0.10, 0.125, 0.15, 0.175, 0.20, 0.25, 0.30}.

To assess whether the classifier tracked the magnitude of true epistasis rather than a single threshold, we performed matched-threshold sensitivity analyses. In FAS, empirical and computational thresholds were swept in parallel across T ∈ {0.05, 0.075, 0.10, 0.125, 0.15, 0.20, 0.25, 0.30, 0.40}. In MST1R/RON, where empirical and predicted quantities are on different scales, the classifier threshold was fixed at |residual| ≥ 0.10 and the truth threshold was swept across |Δlog(inc/skip)| ∈ {0.5, 0.75, 1.0, 1.5, 2.0, 2.5, 3.0}. Fold enrichment and statistical significance increased as truth labels became stricter.

### 1000 Genomes matched-arms depletion analysis (146-gene cancer panel)

Within the 146-gene TCGA cancer-splicing panel, we enumerated 1KG within-gene SNV pairs ≤100 nt apart with ≥3 carriers per constituent, and removed pairs with genotype LD r² ≥ 0.2 (data-preparation filter, not an analysis claim). Pairs were split into an observed arm (both variants co-occur in ≥1 individual, n = 14,321) and an unobserved arm (both variants occur individually but never together, n = 14,321), matched 1:1 on gene, log-rarity bin, and inter-variant distance (±2 nt) with a fixed random seed. Both arms were scored with the four-engine pipeline. At each residual threshold τ we report the observed-arm fraction with Wilson 95% CIs and one-sided binomial *P* against the 50/50 null, backed up by a paired McNemar test and a gene-clustered bootstrap. Allele-frequency parity was assessed via gnomAD joint AF and within-1KG carrier rate on the constituent variants at the operating threshold. A splice-site-distance parity check (Kolmogorov–Smirnov, Mann–Whitney) and a CDS-neutral subset restriction (both variants strictly intronic between the focal donor and acceptor) confirmed the depletion is not driven by rarity, splice-site proximity, or protein-coding consequence.

### 1000 Genomes panel-free depletion analysis (O/E framework)

#### Panel-independent cis-pair universe

From 1000 Genomes Project phase 3 [34], we enumerated SNV–SNV cis-pairs via the parsegenomes library (n = 2,504 unrelated samples). Gene eligibility required MANE-select canonical transcripts, gnomAD v4 LOEUF upper confidence interval below 0.85, and ≥10 annotated coding exons [35,36]. Within each eligible gene we self-joined the per-variant carrier lists to extract ordered pairs satisfying: both ref and alt single-nucleotide (excluding indels and multi-allelics); inter-variant distance 1–100 nt; each constituent observed in ≥3 unique 1KG samples. Joint carrier counts n_both were the intersection of the two carrier lists. Splice-site distance d_ss_min was the minimum nucleotide distance from either constituent to any annotated acceptor or donor across all transcripts of the gene, computed by binary search over per-gene sorted splice-site arrays. Pairs with measurable linkage disequilibrium per TopLD (EUR superpopulation, r² ≥ 0.2) were excluded to remove shared-haplotype contamination. The final universe comprised 124,888 cis-pairs across 1,746 genes.

#### Splicing-impact scoring

Each pair was scored through four independent splicing predictors (SpliceAI-pytorch, OpenSpliceAI, Spliceformer, Pangolin) via the oncosplice framework on NVIDIA A10G GPUs in per-pair mode (separate model forward passes on wild-type, *m*_1_-only, *m*_2_-only, and *m*_1_ + *m*_2_ contexts within a 5,000-nt window centered on the pair midpoint). The per-site residual was Δ*ψ*_combined_ − (Δ*ψ_m_*_1_ + Δ*ψ_m_*_2_) at every annotated splice site within 100 nt of the pair. The per-pair maximum absolute residual was the disruption score. Per-pair mode avoids the gene-wide-center cropping artifact present in batch mode.

#### Test universe and consensus filter

Statistical analyses were restricted to pairs at inter-variant distance ≥30 nt to exclude clustered-mutagenesis events (APOBEC and CpG-driven multi-nucleotide variants). Pairs were classified as splicing-disruptive if ≥2 of the 4 engines independently called residual ≥ 0.10 (consensus 2-of-4); neutral if all 4 engines called residual < 0.01. The consensus threshold was chosen by sensitivity analysis: the union (≥1 of 4 calls ≥ 0.10) admitted single-engine false positives that diluted signal (ratio 0.92, P = 0.81), whereas the strict 4-of-4 set was statistically underpowered (n = 18 pairs). The 2-of-4 consensus retained 110 strong pairs across 95 genes within the test universe of 88,369 pairs after distance and LOEUF filters.

#### Statistical framework

For each pair we computed the marginal-independence expectation *E*_indep_ = *n*_mut1_ ⋅ *n*_mut2_/2504. The headline statistic was the aggregate depletion ratio *R* = (∑_strong_ *n*_both_ / ∑_strong_ *E*_indep_)/(∑_below_ *n*_both_ / ∑_below_ *E*_indep_). Individual-variant selection is absorbed in *E*_indep_ and cancels in the ratio; *R* measures deviation from independence beyond the shared haplotype baseline (*R*_neutral_ ≈ 2.62 empirically; cis-haplotype co-inheritance, not independence). Three significance procedures were applied: (1) *cluster-robust Poisson regression* — *n*_both_ modeled as Poisson(*E*_indep_ ⋅ exp(*β* ⋅ strong + *γ* ⋅ *X*)) with covariates *X* = {log*d*_pair_, log*d_ss_*,LOEUF} and gene-clustered Liang–Zeger sandwich standard errors (statsmodels GLM with cov_type=‘cluster’). The naive Poisson fit exhibited Pearson dispersion ≈ 9.4 from within-gene haplotype correlation; gene-clustered SEs are the appropriate adjustment. (2) *Stratified-matched permutation* (2,000 iterations, fixed seed): for each strong pair we identified its 30 nearest neutral neighbors in {log*E*_indep_, *d*_pair_, *d_ss_*,LOEUF} (sklearn NearestNeighbors, Euclidean), randomly drew one matched-neutral per strong pair per iteration, and recomputed the aggregate ratio against the matched-neutral pool. The p-value is the empirical fraction of iterations in which the ratio exceeded unity. (3) *Quasi-Poisson* (Wald SE scaled by 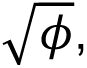 where *φ* is the dispersion parameter) was reported as a parametric upper-bound check.

#### Direction split

Per-site residuals were partitioned by sign into rescue (residual ≥ +0.10 at any site) and deletion-synergy (residual ≤ −0.10 at any site). The deletion-versus-rescue depletion ratio was computed against the all-engine-neutral background, with the asymmetry serving as a falsification test: any confound that did not distinguish splicing loss from splicing gain would predict equal depletion in both classes.

#### Robustness sweeps

Sensitivity analyses varied the residual threshold (*τ* = 0.05–0.25), inter-variant distance minimum (20–60 nt), splice-site distance cap (5–100 nt), and consensus stringency (1-of-4 through 4-of-4). Outlier sensitivity was tested by sequential removal of the top-*K* pairs by observed *n*_both_. Per-gene leave-one-out jackknife dropped each contributing gene’s pairs in turn and recomputed *R*. Constituent allele-frequency parity was tested via Kolmogorov–Smirnov on *n*_mut1_, *n*_mut2_, log*E*_indep_, and constituent AF; no significant differences were observed (all *P* > 0.14).

Full pipeline code and the consolidated 4-engine residual parquet (123,916 rows × per-engine residuals + consensus flags + LOEUF) will be deposited on Zenodo upon publication, with reproducibility entrypoints consolidate.py, recompute.py, and audit_sources.py.

### ClinVar enrichment and reclassification candidates

A synthetic ClinVar pair set was constructed from nearby ClinVar variant pairs separated by ≤20 nt and lying within ±10 nt of an annotated splice site [37]. We sampled 3,000 pairs in each of six pair-pathogenicity strata: benign or likely benign by benign or likely benign (B×B), benign by conflicting (B×C), benign by pathogenic or likely pathogenic (B×P), conflicting by conflicting (C×C), conflicting by pathogenic (C×P) and pathogenic by pathogenic (P×P). Per-variant protein-effect annotations were assigned using VEP [38].

For each stratum, we compared the fraction of protein-silent pairs called splicing-epistatic at |residual| ≥ 0.10 with the corresponding fraction among pairs containing at least one protein-altering variant. We reported fold enrichment and one-sided Fisher exact *P* values. Across the five non-background strata, protein-silent pairs were enriched 1.7–2.1-fold for splicing-epistatic calls relative to protein-altering pairs. Mantel-Haenszel pooled odds ratios were computed across all six strata and across the five non-background strata. Among protein-silent pairs called epistatic, synergy outnumbered rescue by approximately 4:1 after applying the additive-null saturation filter.

For candidate reinterpretation, each pair containing a variant of uncertain significance or conflicting interpretation was exported with its partner variant, pathogenicity stratum, predicted event type and residual direction. A variant of uncertain significance paired with a pathogenic variant in a high-confidence synergistic call was flagged as candidate pathogenicity evidence; a variant of uncertain significance paired with a benign variant in a rescue call was flagged as possible separation-of-function evidence. These entries are reported as hypotheses for functional follow-up, not as clinical reclassifications.

### Anchor-first rescue-partner scan

We selected 767 ClinVar pathogenic or likely pathogenic missense variants in OncoKB oncogenes whose single-variant SpliceAI prediction activated a cryptic splice site with |ΔPSI| ≥ 0.10, representing the KRAS Q61K class. For each anchor variant, we enumerated nearby candidate partners within ± 100 nt from TCGA somatic variants, ClinVar variants and 1000 Genomes neighbours. Each anchor-partner double variant was scored with SpliceAI alone. A single engine was used because this analysis was intended as a candidate-generating screen over a large enumeration rather than as a calibrated classifier.

A partner was called a strict rescuer when the double-variant sequence restored the canonical pattern under the four-class rescue rule. Ninety-eight of 767 anchors carried at least one strict rescue partner, yielding 255 anchor-partner calls across 51 genes. A permissive sign-aware relaxation admitting sub-threshold canonical-recovery residuals identified 648 anchors and 5,100 candidate pairs; this relaxed set was considered an opportunity-driven upper bound. The ranked per-anchor table is reported as Supplementary Data S8.

### TCGA RNA-seq concordance screen

The TCGA RNA-seq concordance analysis used TCGA-supplied STAR junction read counts. From the TCGA somatic double-variant catalog, we retained pairs for which each constituent variant had at least three carriers, the pair itself had at least three carriers, and at least one pair carrier had RNA-seq data. This yielded 14,802 unique pairs. Annotated splice junctions within ± 50 nt of each pair were scanned, yielding 204,988 candidate pair-junction tuples. Coverage filters requiring at least 5 reads at the focal junction, at least 20 gene-wide junction reads and at least 10 matched-background patients left 16,486 pair-junctions.

For each candidate pair-junction, site usage was computed as the fraction of gene-wide junction reads mapping to the focal junction. Junctions were assigned to the relevant donor or acceptor coordinate with ± 2 bp tolerance after strand translation. Each carrier was compared with a within-cohort background of non-carrier patients with no mutations within a ± 500 nt confounder window at variant allele fraction greater than 0.10. The background was matched on gene-wide junction coverage. Tier 1 used background patients with gene-wide junction coverage within 0.5× to 2× the carrier’s coverage; if fewer than 10 background patients were available, tier 2 widened the range to 0.25× to 4×. Carriers with fewer than 10 matched-background patients after tier 2 were dropped. Patients carrying mutations with VAF ≥ 0.10 in any of eleven core splice-factor genes were excluded symmetrically from all arms: SF3B1, U2AF1, U2AF2, SRSF2, ZRSR2, RBM10, PRPF8, SF3B3, SF1, SRSF1 and RBM39. The carrier z-score was computed as z_usage = (carrier_usage − bg_mean) / max(bg_std, 0.01).

Pair-junctions were classified empirically without using engine predictions. A pair-junction was classified as a double-carrier junction-loss event when the double-carrier median usage was at least 0.01 below the matched background and, where single-variant carriers were available, below each single-carrier median. A pair-junction was classified as empirical rescue when at least one single-carrier arm dropped below background and the double-carrier arm recovered within 0.005 of background. Of the 16,486 surviving pair-junctions, 2,012 were classified as double-carrier junction-loss events and 126 as empirical rescue. For approximately 90% of junction-loss events, no single-variant carrier was available, so the empirical label establishes a double-carrier junction-loss phenotype rather than direct empirical non-additivity; direct empirical non-additivity cannot be measured in those cases and is inferred from the engine residual.

For each candidate junction, per-engine predicted double-variant junction change was defined as psi_both − psi_ref, with negative values indicating predicted loss of an annotated canonical splice site. The cross-engine predictor for the headline test was the most negative predicted double-variant junction change across engines. Because the readout is usage of annotated STAR junctions, the RNA-seq concordance test evaluates deletion-synergy events specifically.

For each carrier observation, the VAF used for prediction scaling was min(VAF₁, VAF₂) for double-variant carriers and the observed variant VAF for single-variant carriers. The headline predictor was the cross-engine predicted junction change multiplied by this VAF term. Pearson correlation between this VAF-adjusted predicted junction loss and z_usage was computed separately in double-variant carriers and single-variant carriers. In double-variant carriers, the analysis included 2,149 carrier-junction observations from 1,150 patients and 1,961 pairs and yielded *r* = 0.34. In single-variant carriers, the same predictor was statistically null (n = 748, *r* = 0.03, *P* = 0.42).

Because carrier-junction observations are clustered within patients and pairs, significance was assessed using clustered summaries and resampling rather than raw observation count alone. Collapsing to one observation per patient gave *r* = 0.34 (*P* = 2.6 × 10⁻³²); collapsing to one observation per pair gave *r* = 0.37. A patient-level bootstrap gave a 95% confidence interval of 0.26–0.41. Spearman correlation was also reported.

TCGA variants are not molecularly phased. We therefore refer to double-variant carriers as putative-cis. In the RNA-seq-evaluable junction-loss set, constituent VAFs were highly concordant: Pearson *r* = 0.97 across 1,977 pairs and 2,165 carrier observations, median |ΔVAF| = 0.006, and 96.7% of observations within 0.10 VAF. These matched allele fractions support a shared tumor-cell population and are consistent with a cis local template, while leaving molecular phase formally unresolved.

For sensitivity analyses, correlations were recomputed across thresholds on the cross-engine minimum residual τ ∈ {0, −0.01, −0.02, −0.03, −0.05, −0.07, −0.10}. A complementary outcome-based analysis selected the top 500 pair-junctions by measured |measured shift_both| and recomputed double-carrier and single-carrier correlations.

### TCGA discovery scan

All somatic variant pairs separated by ≤ 100 nt within protein-coding genes in TCGA were enumerated. For TCGA, both variants were required to be absent from the matched normal and supported by at least a 1:10 alternate-to-reference allele ratio at the variant site. The full catalog contained 615,499 unique pairs across 17,653 genes, including indels, covering 11,070 patients across 33 cancer types. The SNV-only catalog contained 341,501 unique pairs across 17,496 genes and was used for calibrated downstream analyses including per-gene enrichment, recurrence and convergent-junction analyses. The full catalog was used for descriptive discovery totals where stated.

Each pair was scored by all four engines. Under the 1-of-4 rule, a pair was called splicing-epistatic if at least one engine produced an eligible residual with magnitude ≥ 0.10. This yielded 8,249 candidate epistatic pairs in the full catalog, partitioned into 6,337 synergistic, 1,238 rescue and 674 mixed calls. In the SNV-only subset, the corresponding counts were 3,155 synergistic, 585 rescue and 397 mixed. The stringent all-engine subset required all four engines independently to flag the pair as epistatic at |residual| ≥ 0.10, regardless of whether they agreed on the site, direction or mechanism; this yielded 960 pairs.

VAF concordance was used to assess the putative-cis model. Across classified SNV-only epistatic pairs, constituent VAFs had Pearson *r* = 0.94 and Spearman ρ = 0.93, with median |ΔVAF| = 0.010 and 94% of pairs within 0.10 VAF. In the full catalog including indels, Pearson *r* = 0.94, median |ΔVAF| = 0.0095 and 95% of pairs were within 0.10 VAF. Non-epistatic SNP background pairs also showed high but weaker concordance (Pearson *r* = 0.89, median |ΔVAF| = 0.016, 90% within 0.10). By direction, rescue and mixed calls showed Pearson *r* = 0.98, and synergistic calls showed Pearson *r* = 0.92.

To evaluate whether very close pairs reflected shared local mutational events, pairs were stratified by distance bins of 1–2, 3–5, 6–20, 21–50 and 51–100 nt. For each bin, we summarized constituent |ΔVAF|, COSMIC dinucleotide-substitution signature context for pairs ≤ 2 nt apart [27], the ratio of singleton to joint carriers and the sensitivity of synergistic and rescue counts to excluding pairs separated by ≤ 2 nt. Rescue calls were restricted by default to pairs separated by ≥ 3 nt.

Per-patient burden was computed by joining each epistatic pair to the TCGA per-patient mutation catalog. Per-cohort rates were computed as the fraction of patients in each TCGA project carrying at least one candidate splicing-epistatic event. Tumor mutation burden was obtained from the TCGA mutation catalog. Patients were divided into TMB quintiles, and the fraction carrying at least one epistatic event was plotted against median TMB on log-log axes. The observed slope was compared with reference slopes of 1, corresponding to linear scaling with TMB, and 2, corresponding to a random pair-combinatorics null proportional to TMB².

### Per-gene enrichment and convergent-junction analysis

For each gene with at least five candidate pairs, we tested enrichment of synergistic or rescue pairs against the all-pair background using one-sided hypergeometric tests. Benjamini-Hochberg correction was applied across 12,094 tested genes. Variant classes were assigned using parsegenomes/VEP annotations [38], and pair classes were summarized as order-invariant class-pair labels.

For convergent-junction analysis, genes with at least four epistatic pairs were considered. For each gene, we identified the most frequently targeted acceptor coordinate and the most frequently targeted donor coordinate among that gene’s epistatic pairs, then took the larger of the two counts as the top-junction count. The convergence fraction was defined as the fraction of epistatic pairs in that gene targeting the top junction. Genes with at least 50% of epistatic pairs converging on one junction were reported. Individual hotspot junctions were also identified by re-keying the catalog from variant-pair identity to affected splice-junction coordinate.

### Case studies

For AOX1, a recurrent putative-cis double variant, C44W + G45G, separated by 3 nt in exon 3, was identified in 19 carriers, of whom 18 had survival follow-up. Survival models were fit with lifelines CoxPHFitter. The primary model was a cohort-stratified Cox proportional-hazards regression with carrier status, drug exposure and a carrier × drug interaction term. The cyclophosphamide interaction returned HR = 3.28 (95% CI, 1.33–8.06; *P* = 0.0098). Additional AOX1-substrate drugs tested as controls were vincristine, temozolomide, fluorouracil and BCNU/CCNU, along with a pooled “any AOX1 substrate” variable. TCGA treatment annotations lack timing, dose, line of therapy and indication; these analyses are therefore treated as hypothesis-generating.

For INPP5J, an E744G + V745G putative-cis double variant in exon 10 was identified in 13 total carriers, of whom 7 survived the junction-coverage screen. Intron-10 acceptor usage was compared with a cohort-matched background of 1,003 non-carrier patients. Comparisons used one-sided Mann-Whitney U tests with the directional alternative of reduced usage in carriers. Double-variant carriers showed reduced usage relative to background (*P* = 0.023; median double-carrier usage 0.0695 versus median background usage 0.0909). The E744G-only arm was not significant (n = 8, *P* = 0.28); the V745G-only arm was nominally significant but weaker (n = 5, *P* = 0.036). These small-arm tests were interpreted cautiously.

For TP53, 16 splicing-epistatic putative-cis double variants were identified by the cross-engine SNV-only filter across 17 TCGA patients, each private as an exact variant pair. The convergent-junction analysis identified the TP53 exon-5 donor at chr17:7674859 and acceptor at chr17:7674971 as recurrent targets, each hit by two of the 16 pairs within 10 nt, with a further two pairs landing within the exon-5 splice region without hitting either canonical junction directly (six of 16 pairs converging on the exon-5 splice machinery). A locus-level RNA-seq sub-test was attempted at the exon-5 acceptor junction but was underpowered, with two double-variant carriers and 164 single-variant carriers at the same junction (Mann-Whitney *P* = 0.36).

### Statistical analysis

Pearson and Spearman correlations were computed as indicated. Fisher-z confidence intervals were used for Pearson correlations unless bootstrap intervals are explicitly reported. One-sided hypergeometric tests with Benjamini-Hochberg correction were used for per-gene enrichment. Fisher exact tests were used for ClinVar stratum comparisons, with Mantel-Haenszel pooled odds ratios across strata. Cox proportional-hazards models were stratified by TCGA cohort where specified. Mann-Whitney U tests were two-sided unless a directional alternative is explicitly stated. All confidence intervals are 95%.

### Code and data availability

The Oncosplice software package, which wraps Pangolin, SpliceAI, Spliceformer and OpenSpliceAI and computes the residuals used in this study, will be made available at https://github.com/nicolasalynn/oncosplice. Analysis pipelines for the matched-arms 1000 Genomes construction, ClinVar pair set, TCGA RNA-seq concordance screen, discovery scan, same-event controls, per-gene enrichment, convergent-junction analysis, TMB-scaling analysis and case studies will be made available upon publication or from the corresponding author upon reasonable request. Supplementary Data files report the ClinVar candidate pairs, recurrent TCGA pairs, per-gene enrichment, AOX1 interaction models, same-event controls, TP53 case details and convergent-junction lists.

## DECLARATIONS

### Ethics approval and consent to participate

Not applicable.

### Consent for publication

Not applicable.

### Data availability

The somatic-mutation data used in this study were generated by The Cancer Genome Atlas (https://www.cancer.gov/tcga) and can be downloaded from the Genomic Data Commons (https://portal.gdc.cancer.gov/). Multiple-sequence alignments were accessed from UCSC (https://hgdownload.soe.ucsc.edu/downloads.html#human). Genome annotations were accessed from Ensembl release 113 (https://ftp.ensembl.org/pub/release-113/genbank/homo_sapiens/). 1000 Genomes Project phase-3 variant calls were accessed via the International Genome Sample Resource (https://www.internationalgenome.org/). ClinVar pathogenicity annotations were accessed from NCBI ClinVar (https://www.ncbi.nlm.nih.gov/clinvar/). The Oncosplice software package underlying the four-engine cross-engine residual computation will be made available at https://github.com/nicolasalynn/oncosplice upon publication. The processed datasets relating to splicing-epistatic events are included with the article as Supplementary Data S1 to S9 plus Supplementary Figure S2. Per-analysis splicing-epistatic putative-cis double-variant pair lists, and the analysis source code, are available from the corresponding author upon reasonable request.

### Additional files

• Supplementary Data S1 — Per-pair ClinVar reclassification candidates derived from putative-cis double-variant pathogenicity-shift evidence (Section 2).

• Supplementary Data S2 — Recurrent synergistic and rescue pairs from the TCGA discovery scan (Section 4).

• Supplementary Data S3 — Per-gene hypergeometric enrichment results across the 12,094 genes tested (Section 4).

• Supplementary Data S4 — AOX1 × cyclophosphamide interaction model with per-drug controls (Section 4).

• Supplementary Data S5 — Same-event control: per-distance-bin VAF concordance, COSMIC DBS context, and independence summaries (Section 4).

• Supplementary Data S6 — TP53 case-study detail: per-pair carrier metadata, splice-junction targeting, RNA-seq sub-test (Section 4).

• Supplementary Data S7 — Convergent-junction gene list: 54 loci where ≥ 50 % of a gene’s splicing-epistatic pairs target a single splice junction (Section 4).

• Supplementary Data S8 — Ranked anchor–rescuer candidate list: 98 OncoKB-oncogene pathogenic/likely-pathogenic missense “anchors” (KRAS Q61K class) that misspice, with their predicted cis-rescue partners, across 51 genes (Section 2). Computational candidates for experimental follow-up; not experimentally validated.

• Supplementary Data S9 — Convergent-junction hotspots: 23 splice sites each targeted by ≥ 5 independent private putative-cis double-variants in different patients, with gene, junction coordinate, donor/acceptor type, and pair and carrier counts (Section 4).

### Authors’ contributions

N.L. and T.T. conceived the study. N.L. performed all analyses and wrote the manuscript.

## Acknowledgements

Not applicable.

